# Prussian blue nanoparticle-mediated photothermal therapy defines a thermal dose threshold for durable tumor control with B7-H3 CAR T cells

**DOI:** 10.64898/2026.11.30.769978

**Authors:** Samantha J. Chin, Serge Yaacoub, Zhongzhen Yi, Kajal Chaudhry, Grace E. Olsson, Rohan V. Patil, Sveta V. Jagannathan, Elizabeth E. Sweeney, Dalia Haydar, Catherine M. Bollard, Rohan Fernandes

**Affiliations:** George Washington Cancer Center, School of Medicine and Health Sciences, George Washington University; Washington, DC, USA; Department of Microbiology, Immunology & Tropical Medicine, The George Washington University; Washington, D.C., USA; The Integrated Biomedical Sciences Program, School of Medicine and Health Sciences, George Washington University; Washington, DC, USA; Center for Cancer and Immunology Research, Children’s National Hospital; Washington, DC, USA; Department of Biochemistry & Molecular Medicine, School of Medicine and Health Sciences, George Washington University; Washington, DC, USA; Department of Medicine, The George Washington University; Washington, D.C., USA; Fischell Department of Bioengineering, University of Maryland; College Park, MD 20742

**Keywords:** photothermal therapy, Prussian blue nanoparticles, thermal dose threshold, CAR T cell therapy, tumor stromal remodeling, combination therapy, solid tumor

## Abstract

Chimeric antigen receptor (CAR) T cell therapy remains limited in solid tumors by antigen heterogeneity, poor tumor access, and an immunosuppressive tumor microenvironment. Photothermal therapy (PTT) using Prussian blue nanoparticles (PBNPs) offers a localized strategy to ablate tumor tissue while remodeling physical and immune barriers that restrict cellular immunotherapy. Here, PBNP-PTT is integrated with B7-H3-directed CAR T cells to define how thermal dose governs therapeutic efficacy in neuroblastoma. In human neuroblastoma cell models in vitro, PTT pretreatment increases tumor cell susceptibility to CAR T cell-mediated cytotoxicity and alters cytokine and cytolytic factor secretion. In a syngeneic, immunocompetent 9464D murine neuroblastoma model, PTT induces tumor regression across thermal dose groups, but durable responses occur only after high thermal-dose treatment. High-dose PTT alone produces sustained tumor control in approximately 40% of mice, while combination with B7-H3 CAR T cells increases durable control to approximately 70%. Lower thermal doses provide only transient benefit and do not support durable combination responses. Histological and multiplex immunofluorescence analyses show that effective thermal dosing disrupts stromal architecture and is associated with innate immune remodeling. These findings identify thermal dose as a critical design parameter for nanoparticle-enabled PTT strategies that condition solid tumors for combinations with CAR T cell therapy.

**Table of Contents:** Prussian blue nanoparticle-mediated photothermal therapy establishes a thermal dose threshold associated with durable tumor control in combination with B7-H3 CAR T cells. High thermal-dose treatment remodels stromal and innate immune-associated features of the tumor microenvironment and improves durable tumor control in an immunocompetent neuroblastoma model, identifying thermal dose as a key design parameter for combination nanoimmunotherapy.

Prussian blue nanoparticle-mediated photothermal therapy defines a thermal dose threshold for durable tumor control with B7-H3 CAR T cells

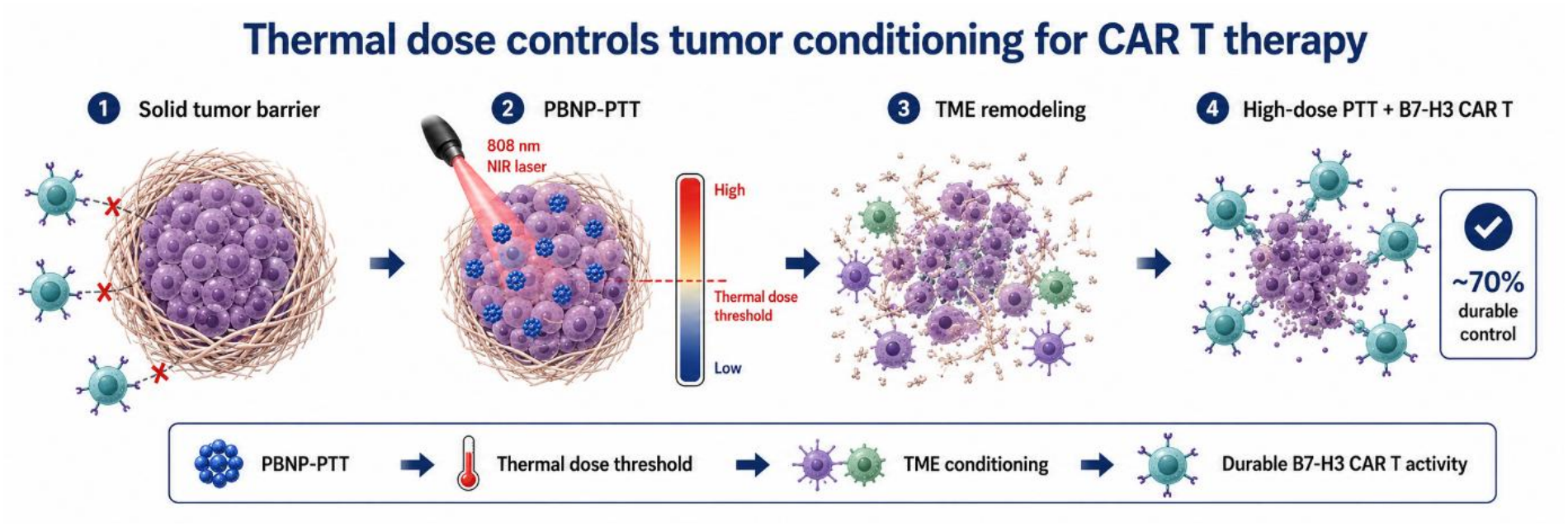

## 1. Introduction

Chimeric antigen receptor (CAR) T cell therapy has achieved remarkable success in hematologic cancers but faces persistent barriers in solid tumors, including antigen heterogeneity, local physical barriers to immune cell distribution and engagement, and an immunosuppressive tumor microenvironment (TME).^[1,2]^ Despite advances in antigen discovery and engineering, clinical outcomes remain inconsistent, underscoring the need for combination approaches.^[3]^ However, current strategies are not without limitations. Lymphodepleting chemotherapy and radiotherapy can transiently enhance CAR T cell expansion and trafficking but at the cost of collateral tissue injury and systemic immunosuppression.^[4,5]^ Checkpoint blockade has shown modest success in reversing CAR T cell exhaustion, yet responses remain inconsistent.^[6]^ Oncolytic viruses and cancer vaccines can prime antitumor immunity by augmenting antigen presentation, but their effects are context dependent and not easily restricted to the intended treatment area.^[7,8]^ Exogenous cytokine support can improve CAR T cell expansion and persistence but remains limited by safety concerns surrounding sustained systemic exposure.^[7]^

Photothermal therapy (PTT) offers a promising strategy to improve the durability of CAR T combination therapy while potentially addressing several limitations of existing combination approaches. It can serve as a desirable adjunct that is minimally invasive, capable of locally modulating the TME, and able to support CAR T cell activity without substantial systemic toxicity. Using near-infrared (NIR) light to activate photothermal agents, PTT induces localized, heat-based tumor cell death with spatial control, offering attributes that align well with the needs of CAR T cell therapy.^[9]^ Prussian blue, an FDA-approved agent for radiocesium and thallium decorporation, can be formulated as nanoparticles (PBNPs) with strong NIR absorption, high photothermal conversion efficiency, and favorable biodegradability.^[10–13]^ Preclinical studies showed that PTT reduces tumor burden in cervical cancer, neuroblastoma, melanoma, glioblastoma, and peripheral nerve sheath tumors.^[14–19]^ Further investigation revealed that, beyond its ablative effects, PTT induces immunogenic cell death and promotes endogenous antitumor immunity.^[12,15,16,20–26]^ More recently, it has been applied ex vivo to generate tumor-specific T cells without predefined antigens.^[27,28]^

Given the barriers to CAR T activity for the treatment of solid tumors and the potential for PTT to amplify the immune response, we hypothesized that PTT would improve the local tumor milieu for CAR T cell therapy by: (1) acutely disrupting stromal architecture and physical barriers within the tumor and (2) inducing immunogenic injury that increases tumor cell susceptibility to CAR T cell-mediated killing (**Figure 1**). Although prior, seminal work has demonstrated that PTT can enhance CAR T cell efficacy in NSG mice, the absence of an intact immune system leaves open questions on how thermal injury remodels the TME and whether defined thermal thresholds are required to elicit durable treatment outcomes.^[29]^ Here, we evaluate a PTT and CAR T cell combination across human neuroblastoma cell lines with distinct MYCN/p-53 backgrounds, and in an immunocompetent neuroblastoma model. This framework enables a physiologically relevant assessment of thermal-dose dependent tumor remodeling and treatment efficacy. B7-H3 (CD276) was selected as a proof-of-concept target antigen given its role as an immune checkpoint, its broad overexpression across solid tumors, and the clinical evaluation of B7-H3-CAR T in multiple clinical trials including for the treatment of neuroblastoma.^[30–33]^ Using this approach, we sought to determine whether PTT-induced thermal injury could: (1) enhance antigen-specific CAR T cell cytotoxicity, (2) enhance tumor regression and prolong survival *in vivo*, and (3) alter structural and innate immune-associated features of the TME that may contribute to combination treatment durability *in vivo*.

**Figure 1.**
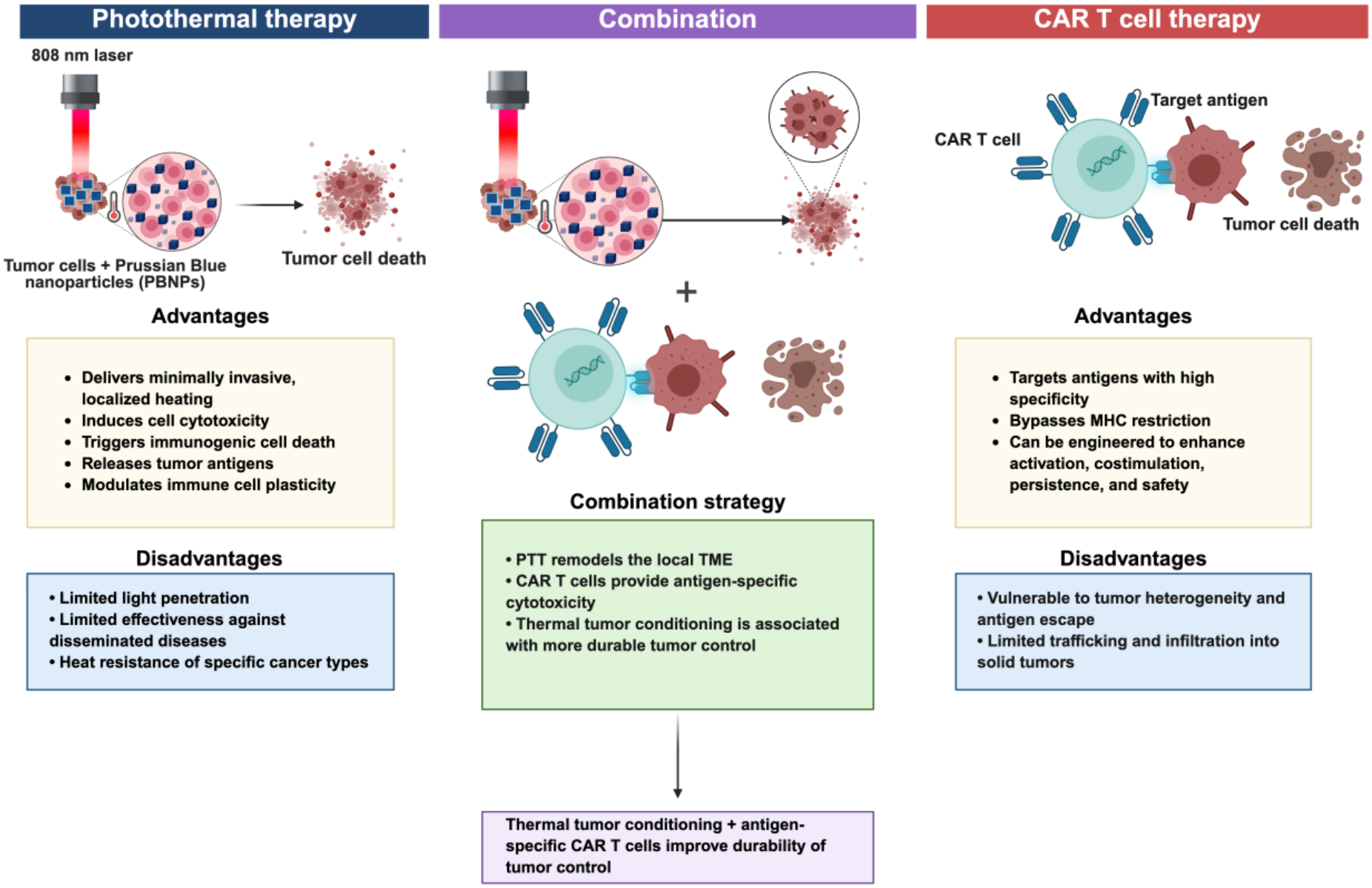
Conceptual model illustrating the rationale for combining PTT and CAR T cell therapy. PTT induces antigen-independent tumor cell death and acutely disrupts structural features of the TME. CAR T cells specifically recognize and kill antigen-expressing tumor cells, but their activity in solid tumors can be constrained by local physical and immunologic barriers. The combination is designed to pair local thermal tumor conditioning with antigen-specific cellular therapy to improve durability of tumor control.

## 2. Results

### 2.1. B7-H3 CAR T cells exhibit antigen-specific cytotoxicity

We assessed basal expression of B7-H3 in the neuroblastoma cell lines SH-SY5Y and LAN-1 following PTT under reproducible, laser power-dependent heating conditions (**Figure S1a-c**). Flow cytometry revealed that surface expression of B7-H3 remained broadly unchanged across treatment groups, although B7-H3 MFI varied at higher PTT powers (**Figure 2a**), indicating that PTT did not alter target antigen expression. Representative histograms (**Figure 2b**) show progressive upregulation of B7-H3 mean fluorescence intensity (MFI) with increasing PTT power except at 1.5W, likely due to decreased viability. Cell viability declined dose-dependently (**Figure S1d**), with SH-SY5Y cells showing greater sensitivity to thermal injury compared to LAN-1. Correspondingly, heat exposure induced a dose-dependent increase in the expression of stress-associated and immunogenic ligands. PTT induced early immunomodulatory markers, such as upregulation of B7H6 and Hsp70 surface expression (**Figure S1e-f**), increased calreticulin exposure (**Figure S1g**) and reduced intracellular ATP levels (**Figure S1h**). These changes were more pronounced in SH-SY5Y compared to LAN-1, mirroring the differential sensitivity observed in heating. Consistent with these observations, our previous work implicated MYCN/p53-associated stress pathways in modulating both thermal responsiveness and downstream susceptibility to killing by *ex vivo*-primed T cells.^[26]^

**Figure 2.**
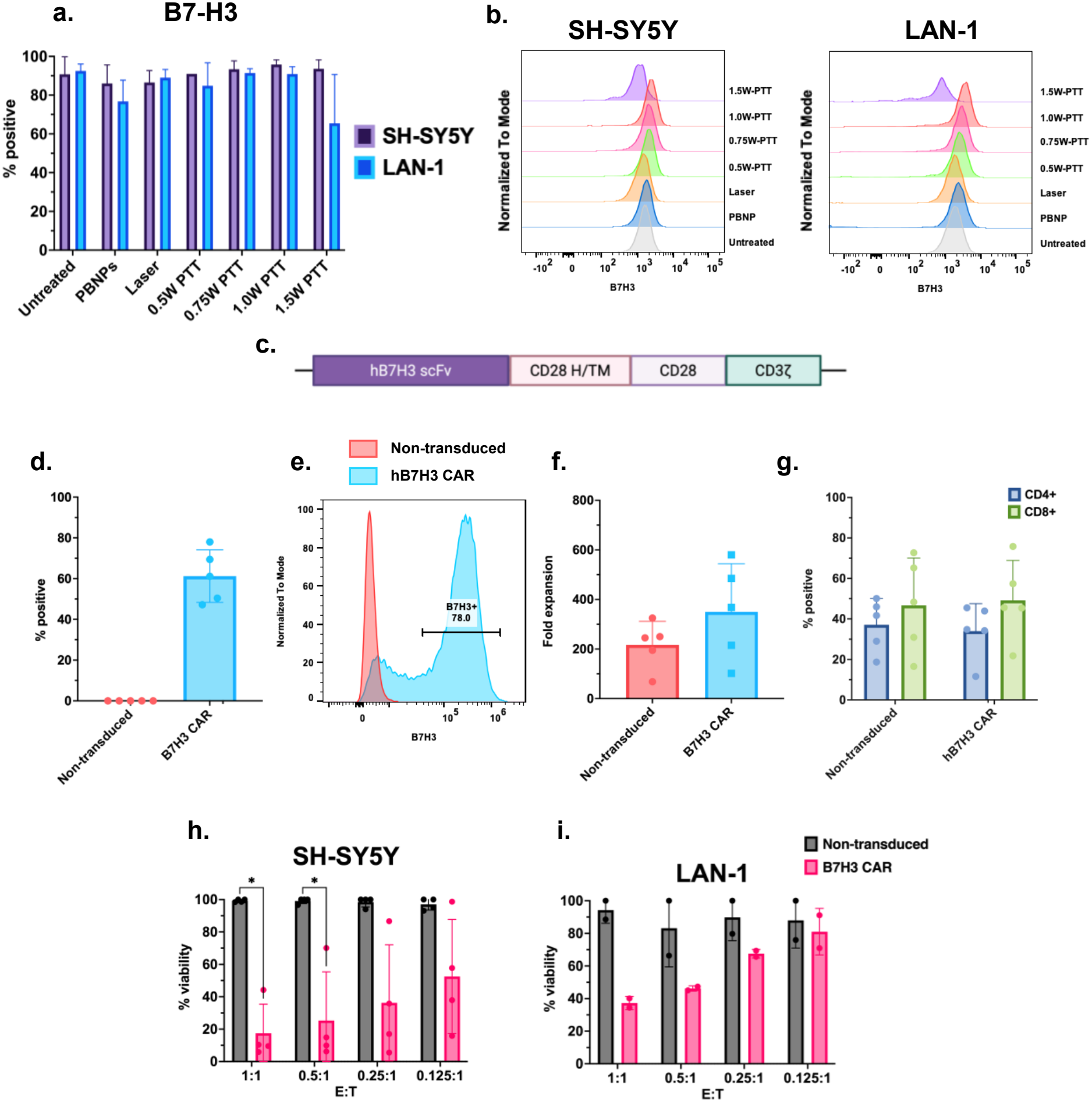
Primary T cells genetically modified with a retroviral vector expressing a B7-H3/CD28z CAR exhibit B7-H3-dependent cytolytic activity against neuroblastoma cell lines. a. B7-H3 is constitutively expressed on neuroblastoma cell lines SH-SY5Y (non-MYCN amplified) and LAN-1 (MYCN-amplified) and its expression is not affected by PBNP-PTT 24 h post-treatment. b. B7-H3 expression remains broadly unchanged across all conditions in both cell lines. c. Scheme of retroviral CAR vector. d. Transduction efficiency of genetically modified T cells (n = 5) was measured by flow cytometry. e. Representative flow analysis of B7-H3 CAR expression on T cells. f. Mean fold expansion of non-transduced and B7-H3 CAR T cells. g. Proportions of CD4 and CD8 after expansion. h. B7-H3 CAR T cells lyse naïve SH-SY5Y in a dose-dependent manner. n = 4 independent experiments. i. B7-H3 CAR T cells demonstrate indicative cytotoxicity towards LAN-1. n = 2 independent experiments. Statistical significance was determined using paired two-tailed t-tests with Bonferroni correction (adjusted α = 0.0125); *p < 0.0125 vs. non-transduced.

To generate B7-H3 CAR T cells, primary human T cells were isolated from healthy donor PBMCs, activated, and retrovirally transduced with B7-H3/CD28ζ CAR vector (**Figure 2c**). Flow cytometry confirmed an average of 61.2% CAR expression (**Figure 2d-e**). Expansion was comparable between the CAR and non-transduced T cells (**Figure 2f**), as were the proportions of CD4⁺ and CD8⁺ subsets (**Figure 2g**). Cytotoxicity assays showed that B7-H3 CAR T cells induced significantly greater cytotoxicity than non-transduced T cells at E:T ratios of 1:1 and 0.5:1 (**Figure 2h**). In contrast, LAN-1 cells were more resistant, with CAR T cell treatment yielding only modest reductions in viability (∼40-70%) and no statistically significant differences from non-transduced T cells (**Figure 2i**). These data demonstrate that, despite B7-H3 expression, LAN-1 cells are relatively less susceptible to CAR T cell-mediated cytotoxicity, consistent with potential intrinsic resistance mechanisms associated with MYCN amplification.^[34]^

### 2.2. Photothermal therapy (PTT) enhances B7-H3 CAR T cell cytotoxicity and alters cytokine and cytolytic secretome profiles *in vitro*

We next tested whether PTT enhances CAR T cell-mediated cytotoxicity. SH-SY5Y and LAN-1 were pre-treated with PBNP-PTT before coculture. Alone, both CAR T cells and PTT induced moderate tumor cell death, with LAN-1 consistently less responsive. The combination of PTT and B7-H3 CAR T cells led to significantly enhanced cytotoxicity in both SH-SY5Y and LAN-1 neuroblastoma cells (**Figure 3a-b**). The expected additive response was calculated using the Highest Single Agent (HSA) model, and across all effector-to-target (E:T) ratios, the observed combination killing exceeded this prediction, producing supra-additive effects in both lines. Mean ΔHSA values across E:T ratios ranged from +∼9–14% in SH-SY5Y and ∼12–30% in LAN-1, indicating measurable improvement over the stronger monotherapy. To account for baseline differences in cytotoxicity, ΔHSA was normalized to the remaining headroom for tumor killing using the fractional excess metric (ΔHSA / [100 – HSA_expected_]). Fractional excess values ranged from 0.2-0.55 in LAN-1 and 0.4-1.0 in SH-SY5Y, showing that the combination achieved 20-100% of the maximal possible additional killing relative to the stronger single agent.

**Figure 3.**
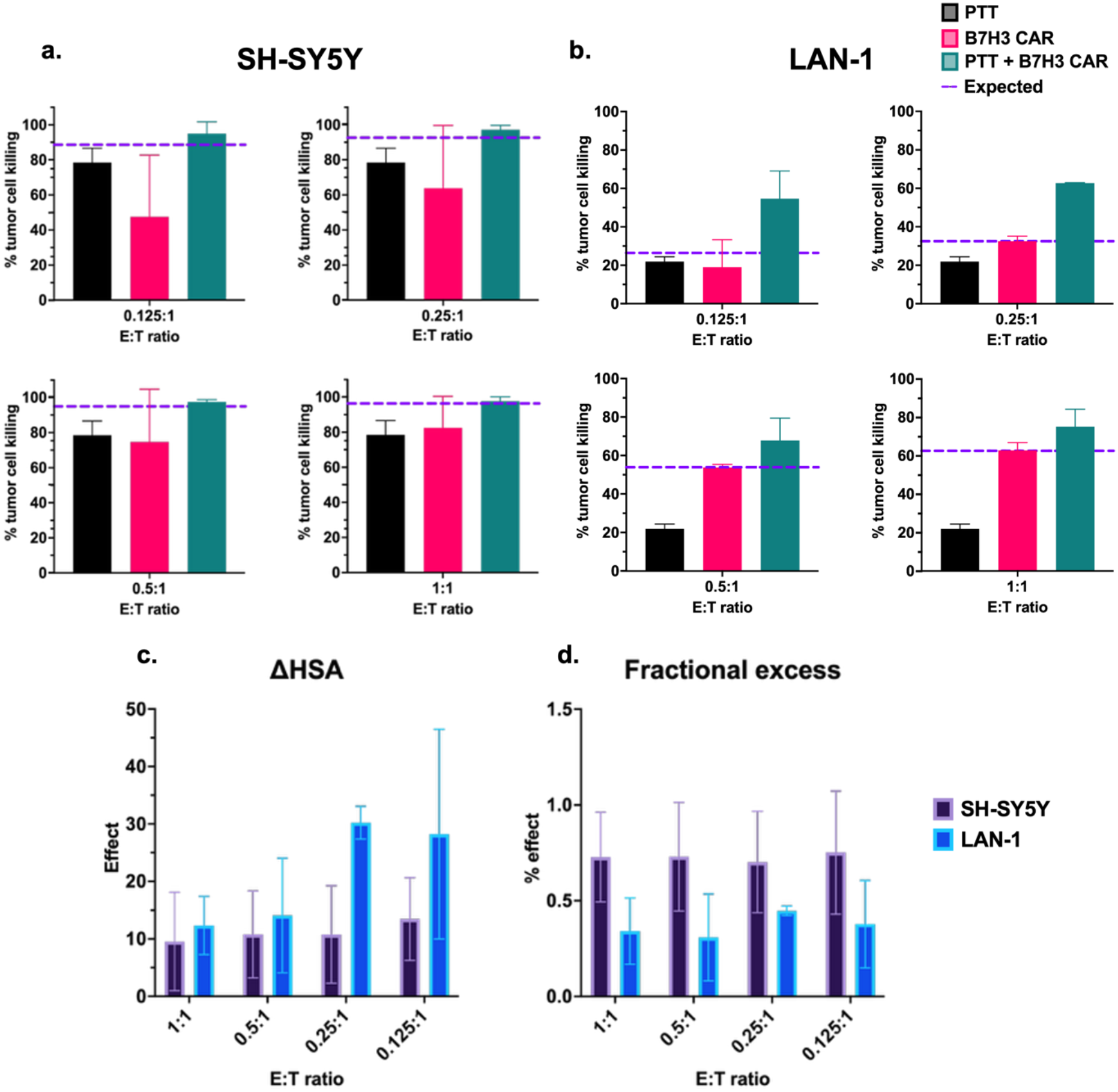
Combination of PBNP-PTT and B7-H3 CAR T cells yields supra-additive cytotoxicity against neuroblastoma. a-b. SH-SY5Y and LAN-1 cells are treated with PTT, allowed to adhere, and are subsequently co-incubated with non-transduced and B7-H3 CAR T cells at varying effector-to-target (E:T) ratios. T cells are gently removed 24 hours later and the viability of the remaining tumor cells is detected using the 3-(4,5-dimethylthiazol-2-yl)−5-(3-carboxymethoxyphenyl)−2-(4-sulfophenyl)−2H-tetrazolium (MTS) assay. The percentage of live tumor cells was calculated using the following formula: [(Absorbance of sample-Absorbance of media only)/(Absorbance of tumor only - Absorbance of media only)] ×100. Expected effects for the combination were computed using the Highest Single Agent (HSA) model, defined as the lower viability of the two single-agent treatments. c. Synergy was quantified as ΔHSA = Observed - HSA_expected_; positive values indicate greater-than-additive cytotoxicity. d. The combination effect was further normalized to the remaining cytotoxic potential using the Fractional Excess metric, calculated as ΔHSA divided by the residual headroom (100 - HSA_expected_). The HSA and Bliss analyses were performed using the same underlying coculture viability dataset to compare combination effects under two reference models.

To compare synergy estimates under a more conservative assumption of independent action, we next applied the Bliss independence model. Combination killing again exceeded the predicted independent effect, yielding positive ΔBliss values consistent with supra-additive cytotoxicity in both lines (**Figure S2a-b**). Mean ΔBliss values trended positive across both SH-SY5Y and LAN-1 models, consistent with modest deviations from Bliss independence across models. Together, these results demonstrate that PTT augments CAR T-mediated cytotoxicity in both neuroblastoma models (**Figure S2c**).

To assess functional changes associated with CAR T cell coculture, we analyzed cytokine and cytolytic protein secretion from the coculture supernatants used in the previous cytotoxicity assays using the LEGENDplex™ Human CD8/NK panel. In SH-SY5Y cocultures, PTT pretreatment significantly increased TNF-α secretion (p < 0.05), with upward trends in granzymes A and B (**Figure 4a-h).** In contrast, PTT selectively enhanced granzymes A/B (p < 0.05), with little change in TNF-α and IFN-γ (**Figure 4i-o**). Notably, IFN-γ and granzyme B remained robustly expressed in both tumor models regardless of treatment. These findings suggest that the immunomodulatory effects of PTT are tumor context-dependent and may be more pronounced in immunologically permissive microenvironments.

**Figure 4.**
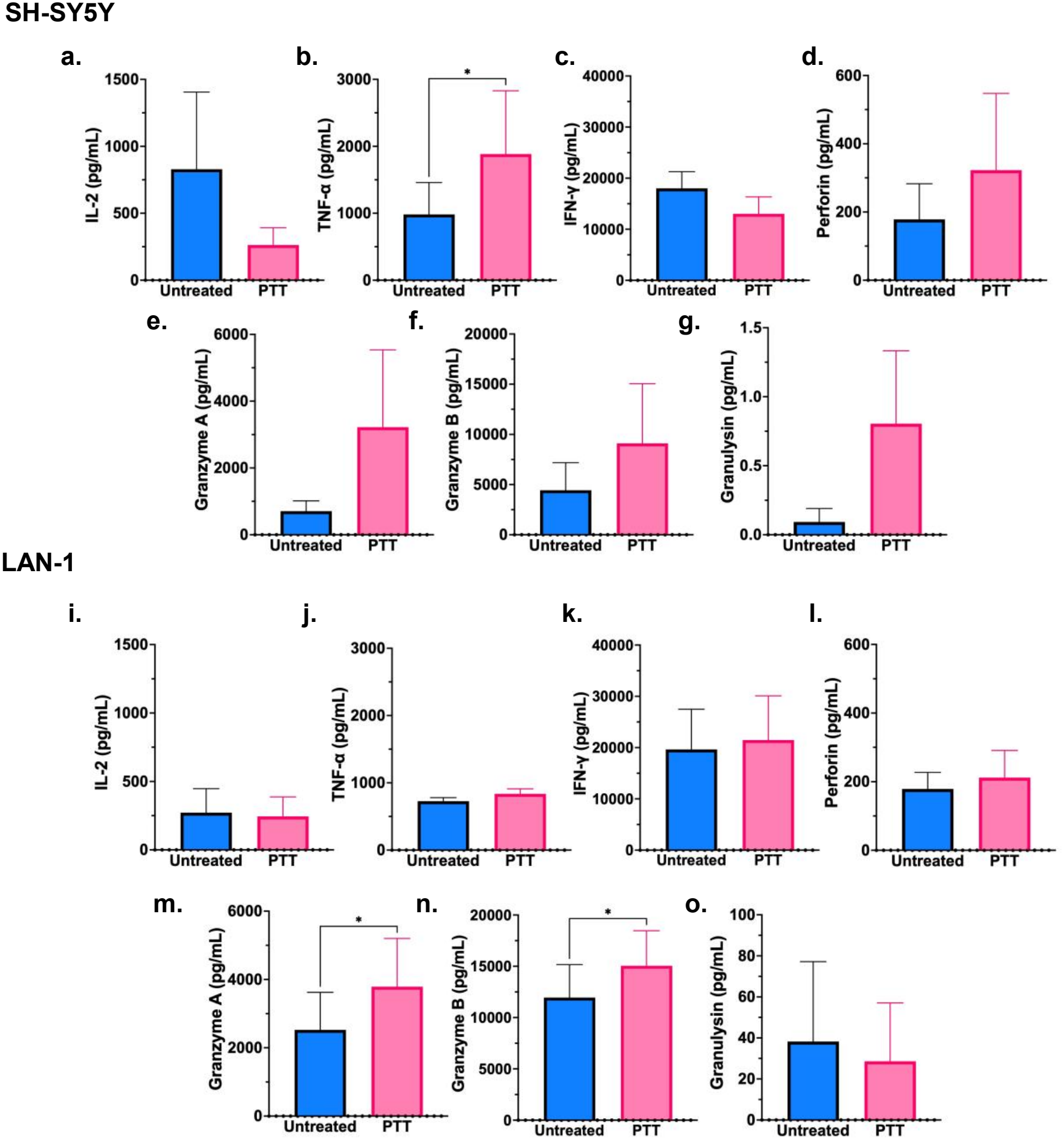
PTT pretreatment induces tumor context–dependent differences in cytokine and cytolytic factor secretion. Supernatants from 24-hour CAR T cell cocultures with SH-SY5Y or LAN-1 cells were analyzed using the LEGENDplex™ Human CD8/NK Panel. (a-h) Cytokine and cytolytic protein concentrations in SH-SY5Y cocultures, including (a) IL-2; (b) TNF-α; (c) IFN-γ; (d) perforin; (e) granzyme A; (f) granzyme B; and granulysin (g). (i-o) Cytokine and cytolytic protein concentrations in LAN-1 cocultures, including (i) IL-2; (j) TNF-α; (k) IFN-γ; (l) perforin; (m) granzyme A; (n) granzyme B; and (o) granulysin. Data represent mean ± SD from cocultures using CAR T cells from two independent donors. Statistical analysis was performed using a paired two-tailed t-test. *p < 0.05.

### 2.3. *In vivo* evaluation of combined PTT and B7-H3 CAR T cell therapy in a syngeneic neuroblastoma model

To assess translational relevance, we evaluated PBNP-PTT combined with B7-H3 CAR T cells in the 9464D syngeneic mouse model, which recapitulates key features of high-risk neuroblastoma (**Figure 5a)**^[35–37]^. Given the modest supra-additive cytotoxicity between PTT and B7-H3 CAR T cells *in vitro* and the thermal resistance of LAN-1 cells, we reasoned that *in vivo* models would allow for higher thermal dosing and more accurate assessment of combination effects.

**Figure 5.**
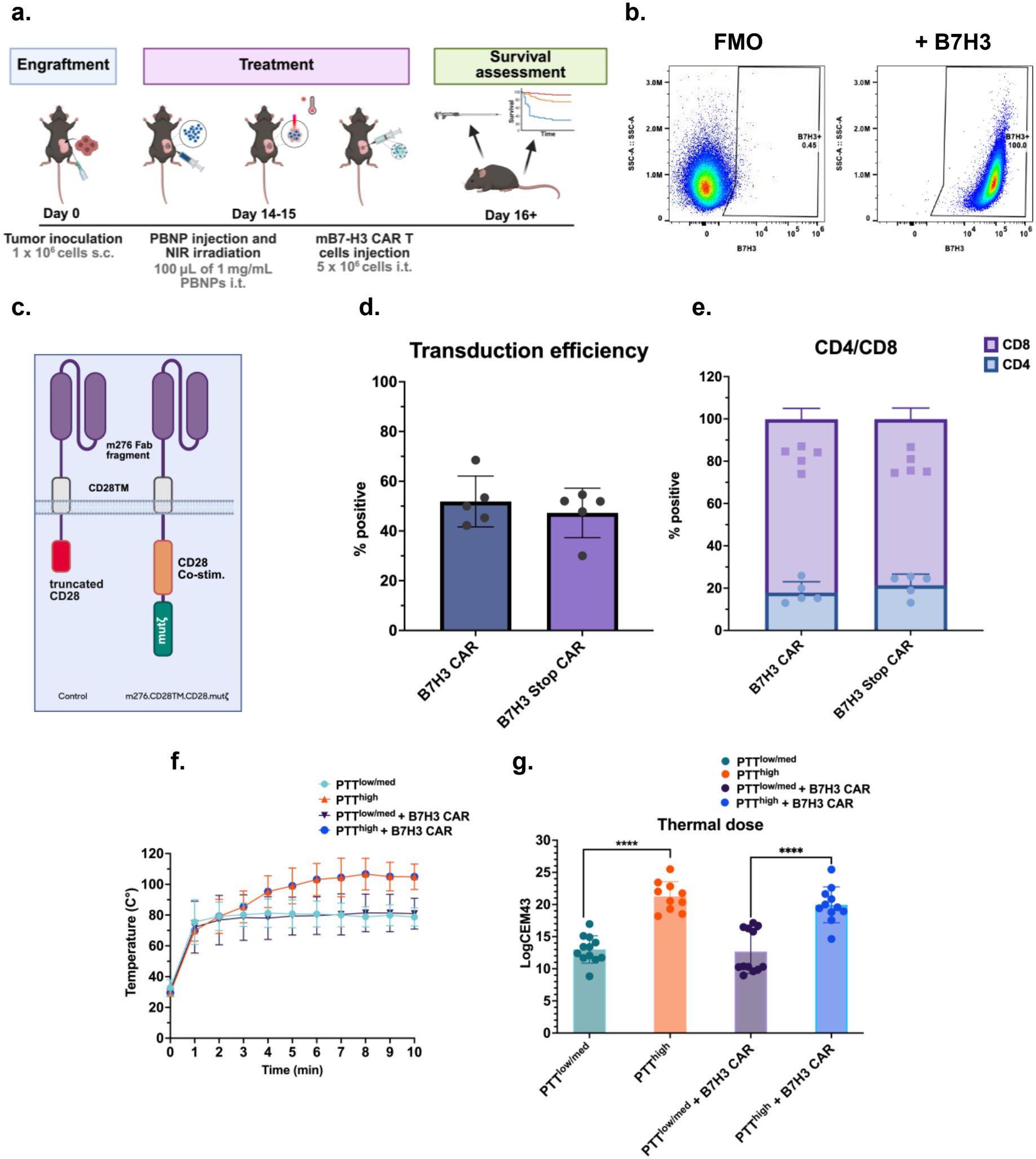
Design and validation of PTT and CAR T cell combination treatment model. a. C57BL/6 mice were inoculated s.c. with 1 x 10^6^ 9464D neuroblastoma cells, treated at various thermal doses, and received i.t. injections of 5 x 10^6^ mB7-H3 CAR T cells the following day. b. Flow cytometry confirmation of B7-H3 surface expression on 9464D cells alongside full-minus-one (FMO) control. c. Murine PBMCs were transduced with either a full-length signaling B7-H3 CAR or a truncated B7-H3 Stop CAR lacking intracellular signaling domains. d. Transduction efficiency, representing the percentage of CAR-positive T cells, was quantified by flow cytometry. e. The CD4/CD8 composition of the transduced T cell products was assessed by flow cytometry. Bars represent mean ± SEM; each dot represents an individual donor (n = 5). f. Average maximum temperatures reached for PTT recorded at every minute for ten minutes. g. Corresponding thermal doses as defined by log(ΣCEM43) values.

We first validated B7-H3 expression on 9464D cells (**Figure 5b**) and subcutaneously engrafted 9464D cells into immunocompetent C57BL/6 mice. Once tumors reached the predetermined size threshold (2–5 mm diameter), mice were randomly assigned to one of nine treatment groups: (1) control (no treatment); (2) PTT alone at low/medium temperatures (<100 °C); (3) PTT alone at high temperatures (>100 °C); (4) B7-H3 CAR T cells alone, administered as a single i.t. injection of 5 × 10^6^ cells; (5) B7-H3 Stop CAR T cells alone (5 × 10^6^ cells, i.t.); (6) combination therapy with low/medium temperature PTT followed 24 h later by i.t. B7-H3 CAR T cell injection; (7) combination therapy with high-temperature PTT followed 24 h later by i.t. B7-H3 CAR T cell injection; (8) low/medium temperature PTT followed 24 h later by i.t. B7-H3 Stop CAR T cell injection; and (9) sequential therapy, consisting of PTT at low/medium temperatures followed 10 days later by i.t. injection of B7-H3 CAR T cells (5 × 10^6^ cells). This design enabled evaluation of temperature-dependent contributions of PTT as monotherapy and in combination with CAR T cells to overall therapeutic efficacy.

Prior to infusion, murine T cells were transduced with either a signaling-competent B7-H3 CAR or a signaling-deficient B7-H3 Stop CAR construct to generate corresponding T-cell products. Transduction efficiencies were consistent across replicates (mean ± SD: 53.4 ± 9.8% for B7-H3 CAR and 47.3 ± 9.6% for Stop CAR), and flow cytometric analysis showed similar CD4/CD8 subset distributions between groups (**Figure 5c-d**). During 10-minute NIR laser exposure, tumor surface temperatures were monitored using thermal imaging. PTT^low/med^ groups peaked below 100 °C, while PTT^high^ groups exceeded 100 °C, with some tumors reaching up to 127 °C (**Figure 5e**). These differences translated into significantly higher cumulative equivalent minutes at 43 °C (CEM43), a surrogate for measuring irreversible thermal injury (**Figure 5f-g**).

### 2.4. High-dose PTT combines with B7-H3 CAR T cells to improve tumor control and survival compared with monotherapies

Tumor regression was evaluated across treatment groups (**Figure 6**). No durable tumor regression was observed in untreated mice (**Figure 6a**), B7-H3 CAR T cell monotherapy (**Figure 6b**), or Stop CAR T controls (**Figure 6c**). Similarly, low/medium thermal dose PTT alone (**Figure 6d**) or combined with Stop CAR T cells (**Figure 6e**) or B7-H3 CAR T cells (**Figure 6f**) produced only transient tumor control, with all mice ultimately relapsing.

**Figure 6.**
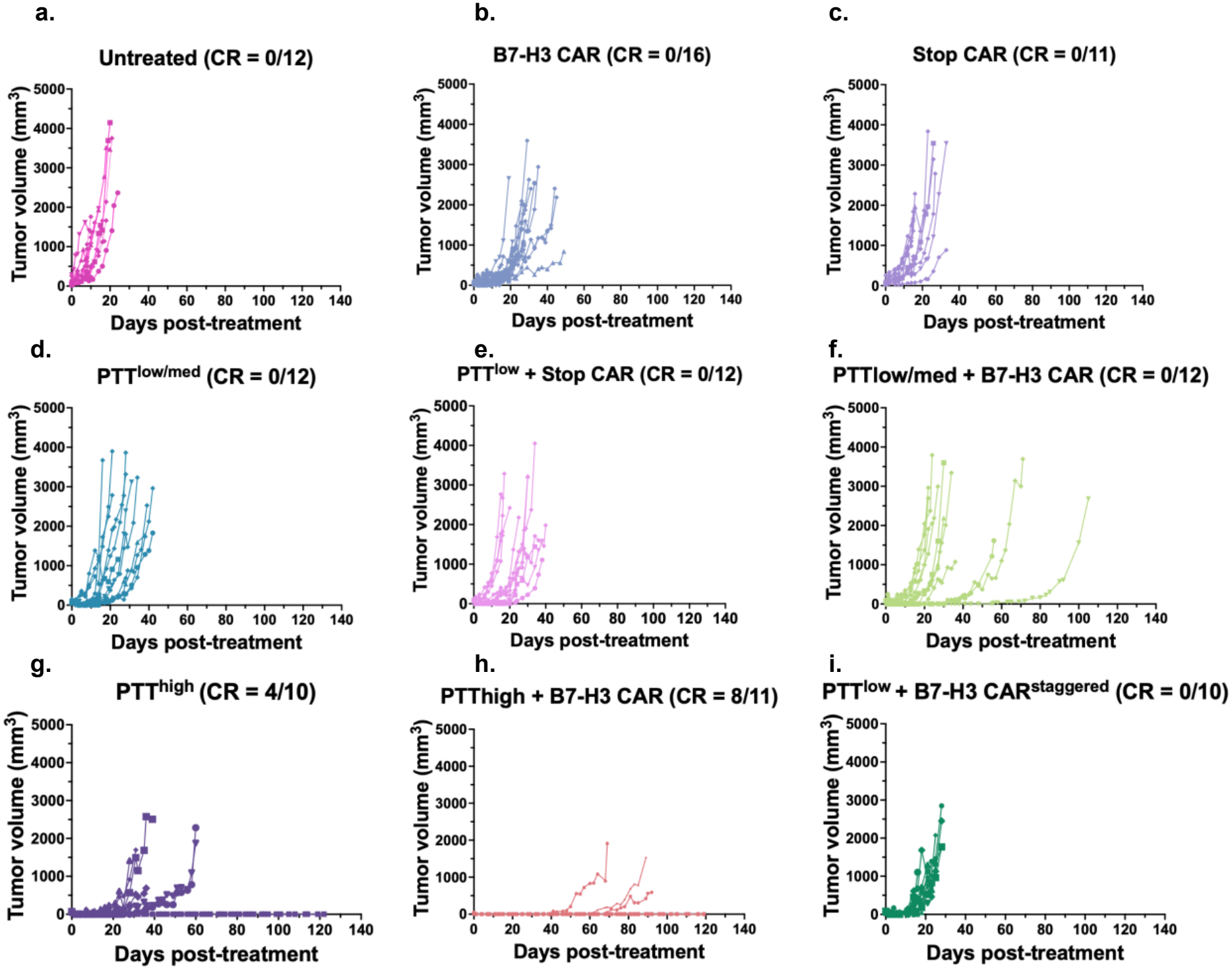
Combined PTT and B7-H3 CAR T treatment reduces tumor burden and prolongs tumor control compared to monotherapies. Tumor volume measurements of untreated (n = 12), mB7-H3 CAR (n = 16), control CAR (n = 11), Stop CAR (n = 11), PTT^low/med^ (n = 12), PTT^low/med^ + Stop CAR (n = 12), PTT^low/med^ + mB7-H3 CAR (n = 12), PTT^high^ (n = 10), PTT^high^ + mB7-H3 CAR (n = 11), and PTT^staggered^ + mB7-H3 CAR (n = 10). Tumor growth monitoring for PTT^high^ and PTT^high^ + B7-H3 CAR groups was administratively censored at day 120 due to planned study termination. Numbers in parentheses represent the number of mice with complete regression (CR) at the study endpoint out of the total mice per group.

In contrast, PTT^high^ alone induced durable complete regression in 40% of mice (4/10; **Figure 6g**). Combining PTT^high^ with B7-H3 CAR T cells further improved therapeutic responses, resulting in durable complete regression in approximately 72% of mice (8/11; **Figure 6h**). These data indicate that high-dose PTT is a potent therapeutic modality on its own, while addition of B7-H3 CAR T cells further increases the frequency of durable complete regression. Delayed CAR T administration 10 days after PTT failed to improve outcomes, with no durable regressions observed in the staggered treatment group (**Figure 6i**). Together, these findings support a thermal dose threshold model in which lower thermal doses may transiently delay progression, whereas higher thermal doses are associated with more durable tumor control after B7-H3 CAR T combination therapy.

Tumor-free survival and overall survival analyses demonstrated marked differences across treatment groups (**Figure 7**). Untreated mice, B7-H3 CAR T cell monotherapy, and Stop CAR controls exhibited rapid tumor progression with limited survival benefit. Similarly, PTT^low/med^ alone or combined with CAR T cells failed to produce durable tumor-free survival. In contrast PTT^high^ alone substantially prolonged tumor-free survival, with a subset of mice achieving durable complete responses. Notably, the greatest benefit was observed in the PTT^high^ + B7-H3 CAR T cell group, in which median tumor-free survival was not reached. Survival analyses demonstrated that durable tumor control was strongly associated with achieving higher thermal doses, particularly in combination with B7-H3 CAR T cells (log-rank χ^2^ = 73.59, df = 7, p < .0001) (**Figure 7a**). To further evaluate the relationship between thermal dose and durability, we correlated thermal dose with tumor-free survival. Pearson correlation analysis showed a significant positive correlation between thermal dose and tumor-free survival (R² = 0.44, p < 0.0001) as shown in both the scatter plot (**Figure 7b**) and correlation matrix (**Figure 7c**).

**Figure 7.**
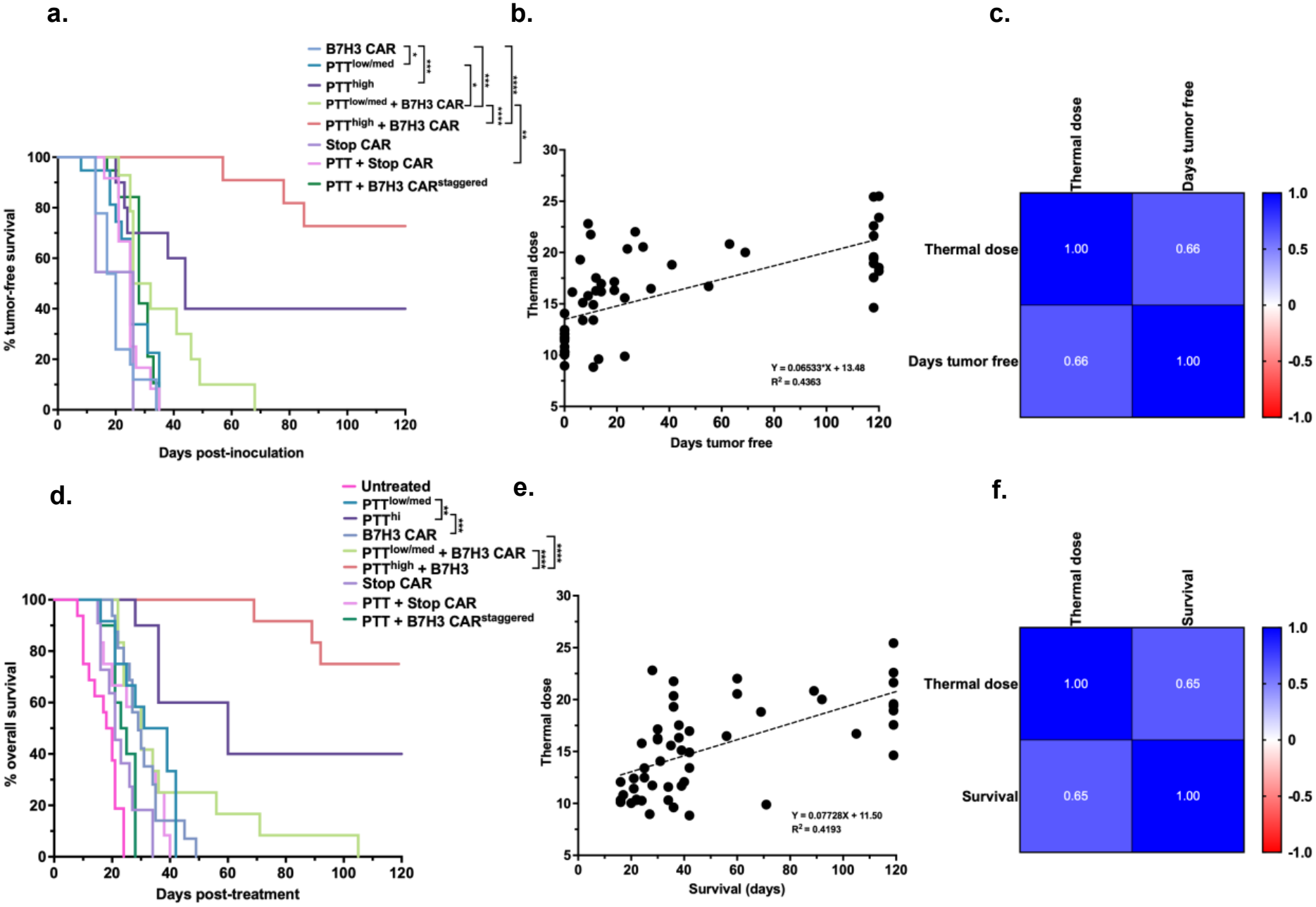
Thermal dose of PBNP-PTT positively correlates with tumor-free durability and overall survival. (a) Kaplan-Meier curves for tumor-free survival across PTT treatment groups. (b) Scatter plot of thermal dose versus days tumor-free with a fitted simple linear regression line (R^2^ = 0.436, p < 0.0001). (c) Pearson correlation matrix for thermal dose and days tumor-free (r = 0.66, p < 0.0001). (d) Kaplan-Meier curves for overall survival across treatment groups. (e) Scatter plot of thermal dose versus overall survival with a fitted simple linear regression line (R^2^ = 0.419, p < 0.0001). (f) Pearson correlation matrix for thermal dose and overall survival (r = 0.65, p < 0.0001). Cohorts analyzed were mice that received PTT (n = 57); each data point represents one mouse. Kaplan-Meier curve comparisons were performed using the log-rank (Mantel-Cox) test. Survival monitoring for PTT^high^ and PTT^high^ + B7-H3 CAR groups was administratively censored at day 120 due to planned study termination. *p < 0.05; **p < 0.01; ***p < 0.001; ****p < 0.0001.

Overall survival analysis similarly favored the PTT^high^ + B7-H3 CAR T cell group, which achieved the greatest benefit with median survival not reached. Untreated mice, B7-H3 CAR T cell monotherapy, and Stop CAR T cell groups exhibited rapid tumor progression, with median tumor survival ranging from 19-29 days. PTT^low/med^ alone modestly prolonged survival (median 35 days), and several mice in the PTT^low/med^ with CAR T experienced transient tumor regression before eventual relapse (median 30 days). In contrast, PTT^high^ + B7-H3 CAR T cells provided the greatest survival benefit. Survival differences were statistically significant (log-rank χ^2^ = 115.2, df = 8, p < .0001) (**Figure 7d**). Thermal dose correlated with overall survival (Pearson r = 0.65, 95% CI: 0.47–0.78, p < 0.0001), and linear regression confirmed this association (R² = 0.42, p < 0.0001) (**Figure 7e-f**). Together, these findings support a thermal dose threshold model in which lower thermal doses may transiently delay progression, whereas higher thermal doses are associated with more durable tumor control after B7-H3 CAR T combination therapy.

### 2.5. PTT disrupts stromal architecture and acutely modulates the tumor microenvironment

The tumor stroma is a major barrier to CAR T cell efficacy in solid tumors. Once viewed as passive structural support, stromal elements such as cancer-associated fibroblasts and dense extracellular matrix are now recognized as active contributors to therapeutic resistance by restricting immune cell infiltration and drug penetration.^[38–40]^ While some strategies aim to redirect CAR T cell targeting toward the tumor stroma have been under intensive investigation, others have focused on sensitizing the tumor stroma to improve immune cell access^[41,42]^. Based on our findings that higher-temperature PTT enhances tumor-free survival, we next evaluated whether thermal injury disrupts stromal architecture and acutely remodels the TME in a manner associated with improved combination treatment durability. To test this, we conducted histopathological and multiplex immunofluorescence analyses to assess structural and cellular changes within the tumor. Hematoxylin & eosin (H&E) staining was used to evaluate tissue architecture, necrosis, and stromal features, while multiplex immunofluorescence (mIF) enabled spatial profiling of immune and stromal cell populations.

To assess how PTT impacts tumor histology, C57BL/6 mice bearing subcutaneous 9464D neuroblastoma tumors were treated and tumor sections were collected 5 hours after treatment for H&E and multiplex immunofluorescence analysis. Whole-slide H&E sections were examined 5 h after PTT (**Figure S3**). These analyses were designed to capture acute tissue injury and early remodeling rather than longitudinal immune evolution. Representative histology from PTT-treated tumors showed disrupted matrix architecture, including loose fibrillar stroma, alterations in collagen deposition, and hyalinizing fibrosis, accompanied by necrosis, hemorrhage, vascular disruption, and thrombosis (**Figure 8a-c**). Blinded semi-quantitative scoring showed that high-temperature PTT increased necrosis, hemorrhage, and vascular disruption, whereas untreated and lower-temperature groups largely retained intact architecture (**Figure S4**).

**Figure 8.**
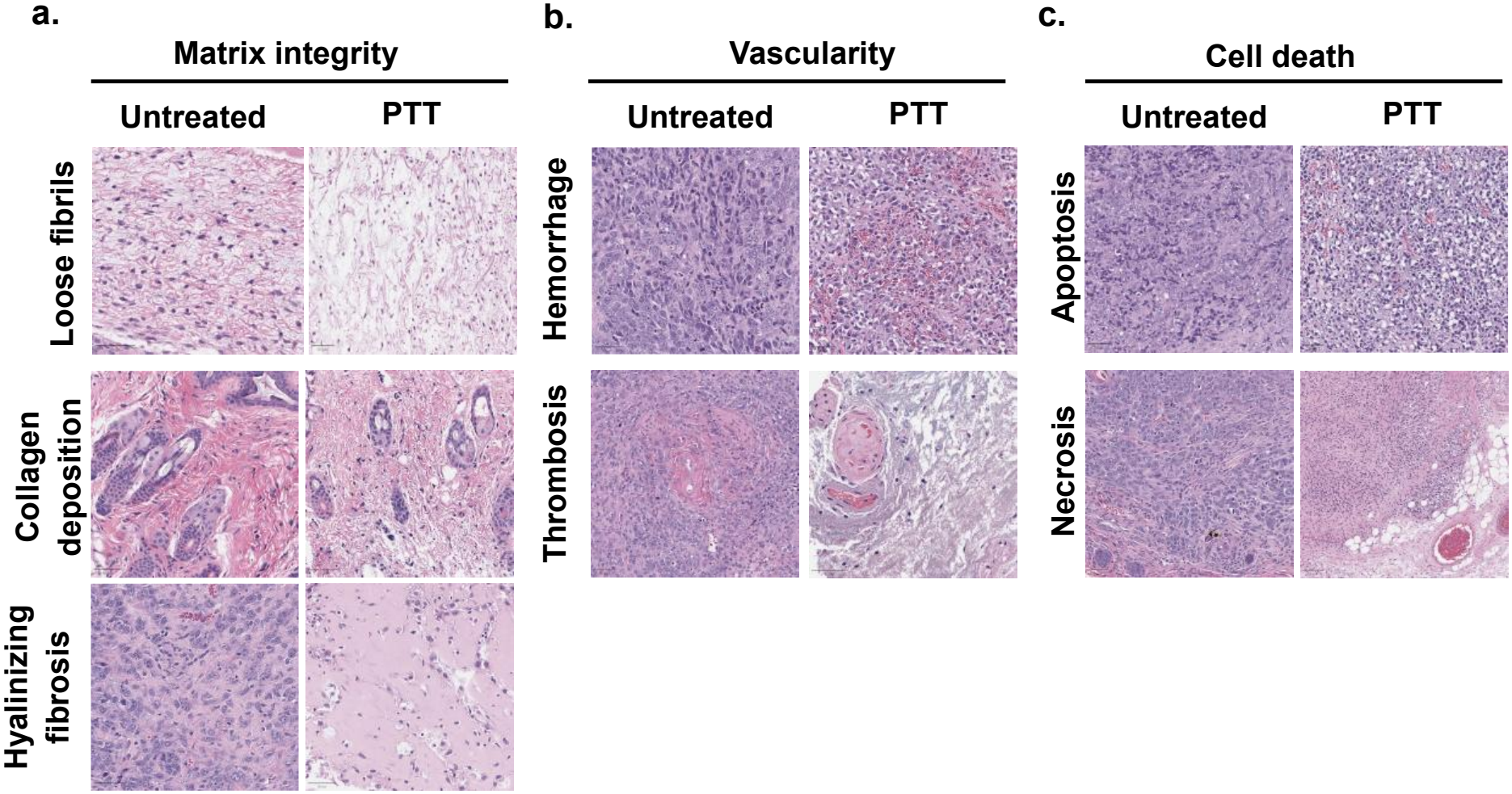
PTT induces acute stromal remodeling and vascular disruption. Representative H&E-stained tumor sections collected 5 h after PBNP-PTT illustrate treatment-dependent changes in (a) matrix integrity, showing loss of fibrillar organization and hyalinizing fibrosis; (b) vascularity, marked by hemorrhage and thrombosis; and (c) cell viability, with regions of apoptotic and necrotic cell death. Scale bar, 50 µm.

### 2.6. Photothermal therapy is associated with acute stromal and innate immune remodeling of the tumor microenvironment

In parallel with histopathological analysis, we profiled stromal and innate immune markers to characterize early TME changes after PTT. Because tissue availability varied across treatment cohorts, multiplex immunofluorescence analyses included n = 1–7 mice per group. Accordingly, these data are interpreted as descriptive trends in acute stromal and innate immune-associated remodeling rather than definitive group-level statistical comparisons. PTT induced rapid stromal remodeling marked by substantial loss of Col1A1 (**Figure 9a**) alongside modest induction of α-SMA expression (**Figure 9b)**. PTT also increased the density and clustering of CD11c+ myeloid/dendritic-lineage cells and CD68+ myeloid/macrophage-lineage cells, consistent with acute innate immune-associated remodeling in thermally injured regions (**Figure 9c-d**).

**Figure 9.**
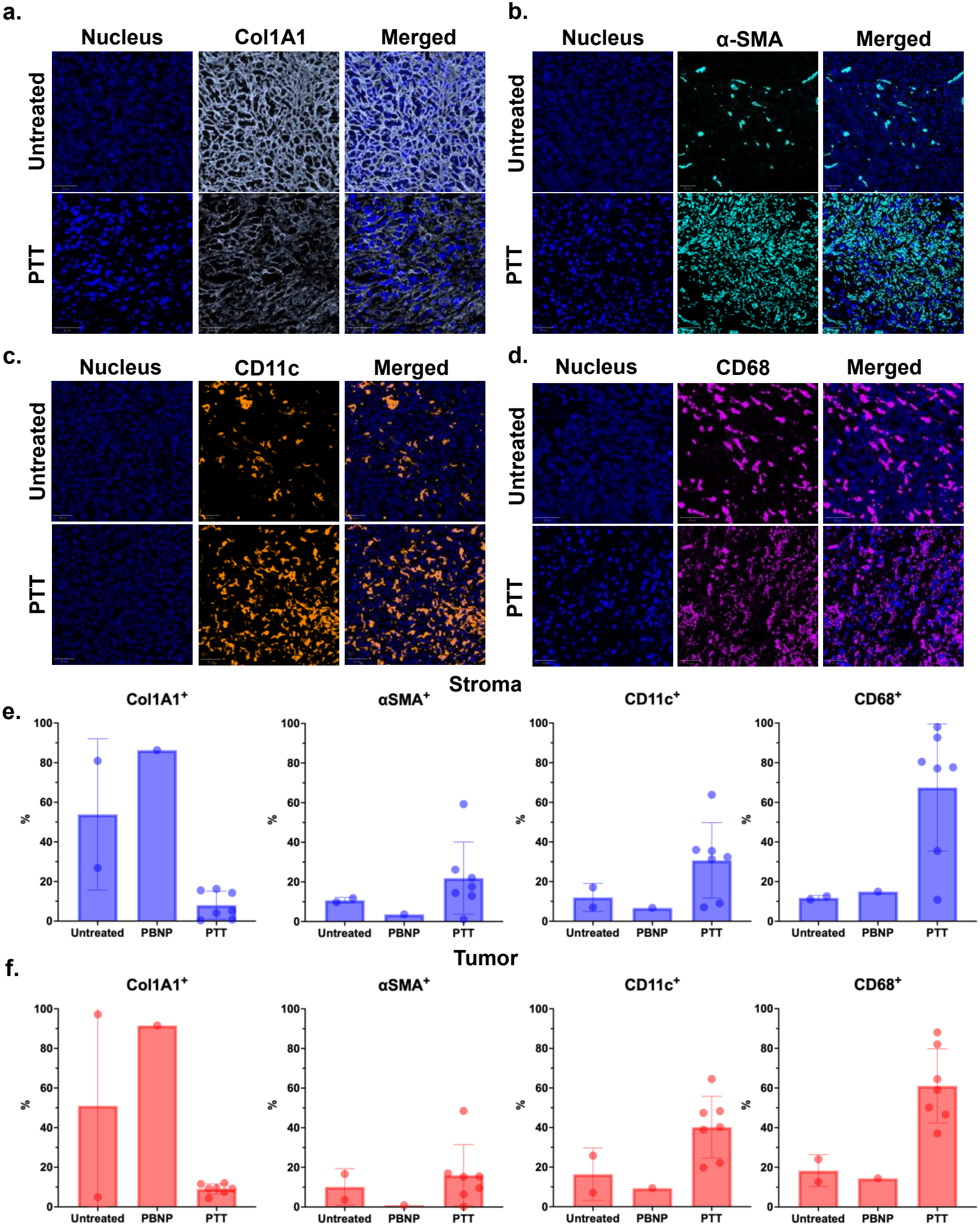
PTT induces acute stromal remodeling and innate immune shifts. Representative immunofluorescence images of tumors collected 5 h after PTT showing changes in (a) Col1A1, (b) α-SMA, (c) CD11c, and (d) CD68. Images are displayed as DAPI (nuclei) single-channel and merged marker-DAPI composites. Quantification of Col1A1⁺, α-SMA⁺, CD68⁺, and CD11c⁺ signals in tumors collected 5 h after PBNP-PTT is shown for the (e) stromal and (f) tumor compartments. Scale bar, 50 µm. Images are representative fields from available tumor sections. Quantification reflects available stromal and tumor compartments from n = 1–7 mice per group, depending on treatment cohort. Because tissue availability varied across groups, these quantitative comparisons should be interpreted as descriptive trends.

Quantification across stromal and tumor compartments demonstrated marked reductions in Col1A1+ signal, including an 8-fold decrease in stromal regions and a 7.2-fold decrease in tumor regions compared with untreated/PBNP controls (**Figure 9e-f**). In contrast, α-SMA+ fibroblast and CD11c+ myeloid/dendritic-lineage cell signals showed modest increases in both compartments, while CD68+ myeloid/macrophage-lineage cells increased 5.3-fold in stromal regions and 3.6-fold in tumor regions.

Representative multiplex IF fields further characterized these histological patterns (**Figure S5).** Loose fibrillar stroma exhibited reduced Col1A1 and minimal α-SMA expression with sparse CD68 and CD11c staining (**Figure S5a**), whereas focal collagen deposition and hyalinizing fibrosis showed relatively preserved Col1A1 with increased α-SMA expression (**Figure S5b-c**). Hemorrhagic regions demonstrated reduced Col1A1, strong α-SMA staining, and marked CD68 enrichment, while thrombotic regions showed robust α-SMA with elevated CD68 and CD11c staining (**Figure S5d-e**). Spearman correlation analysis demonstrated that matrix-loosening features negatively correlated with Col1A1 and α-SMA (ρ = -0.5 and ρ = -0.39, respectively), whereas vascular injury features positively correlated with innate immune markers. Hemorrhage correlated with CD68 (ρ = 0.49) and CD11c (ρ = 0.35), while thrombosis significantly correlated with CD68 (ρ = 0.66, P < 0.05) and CD11c (ρ = 0.85, P < 0.01) (**Figure S5f**). Collectively, these findings suggest that PTT is associated with rapid stromal remodeling and acute innate immune-associated changes within both stromal and tumor compartments. Whole-slide H&E images across treatment groups are provided in Figure S3, and corresponding representative H&E/multiplex IF fields with whole-image correlation analysis are provided in Figure S5.

## 3. Discussion

This study provides proof-of-concept that PBNP-mediated PTT creates a thermal dose-dependent local tumor-conditioning state that is associated with improved durable tumor control when combined with B7-H3 CAR T cells. By incorporating an immunocompetent neuroblastoma model, this system enables evaluation of how acute thermal injury, stromal disruption, and innate immune-associated remodeling correspond with therapeutic outcome. The findings support a model in which PBNP-PTT acts as a local tumor-conditioning modality rather than solely as an ablative treatment.

We compared SH-SY5Y and LAN-1 to directly address whether PTT can overcome MYCN-driven resistance, independent of antigen expression. *In vitro*, B7-H3 CAR T cells were cytotoxic against both SH-SY5Y (MYCN non-amplified) and LAN-1 (MYCN-amplified) neuroblastoma cells, with augmented killing observed when tumor cells were pretreated with PTT. Bliss analysis confirmed supra-additive effects, accompanied by increased secretion of inflammatory cytokines and chemokines, particularly in SH-SY5Y. While both tumor cell lines expressed comparable levels of B7-H3, LAN-1 exhibited reduced responsiveness, consistent with MYCN-associated immune resistance^[34,43]^. PTT pretreatment partially increased susceptibility in this resistant context, potentially through stress-associated changes and inflammatory signaling, including increased secretion of chemokines such as CCL2, CXCL8, and IL-33 that may promote immune cell recruitment and activation.^[22,26,27]^

To evaluate high-dose PTT-induced cell death, we used the 9464D syngeneic, immunocompetent model of MYCN-amplified neuroblastoma to capture the immune-evasive nature of high-risk neuroblastoma and immune interactions and identify a thermal threshold effect. Stratifying PTT by temperature revealed that only high PTT (>100 °C) produced lasting regression and was associated with improved durable tumor control after B7-H3 CAR T combination therapy, whereas lower temperatures triggered sub-ablative injury. Notably, this >100 °C threshold aligns with clinical radiofrequency and microwave ablation, where effective tissue destruction and durable margins generally require even higher intratumoral temperatures (>150 °C)^[44,45]^. Thus, the high-dose condition should be interpreted as focal thermal ablation rather than mild hyperthermia. Furthermore, delayed CAR T cell administration reduced benefit, suggesting that treatment timing relative to acute thermal injury may influence outcome.

Correlation analysis revealed a significant positive relationship between thermal dose and tumor-free and overall survival, supporting thermal dose as a key determinant of long-term efficacy. However, this relationship was not absolute, indicating that additional biological variables influence therapeutic outcome. These findings suggest that achieving a critical thermal threshold is an important determinant of therapeutic outcome. The 5-hour timepoint for histology and IF analysis was selected to evaluate early stromal and immune changes following PTT-induced injury. Histological and IF studies revealed that across PTT groups, we observed increases in apoptosis, necrosis, and vascular disruption versus untreated tumors, though not in a strictly dose-dependent manner. Vascular alterations, including higher vessel density, hemorrhage, and thrombosis, indicate thermal injury-induced vascular instability that can drive acute tumor damage and release damage-associated signals that may contribute to acute immune remodeling. Cell-death markers likewise increased, consistent with direct cytotoxic effects and secondary consequences of vascular compromise. Together, these data show that PTT acutely remodels tumor tissue through cell death, vascular disruption, and reduced cellularity, providing histologic evidence of local tumor conditioning at the time scale preceding CAR T administration.

Using multiplex IF we profiled innate immune and stromal populations to assess how PTT alters the TME. Immunostaining revealed that PTT remodels the TME with reduced collagen synthesis (Col1A1) and enhanced myofibroblast activation (α-SMA), while mesenchymal progenitor cells (PDGFRα) remained the same. These markers capture distinct aspects of stromal remodeling, and their interpretation in the context of thermal injury and cancer progression remains context dependent. Col1A1 contributes to both tumor progression and wound healing in response to thermal injury^[46–48]^, and our findings suggest that PTT may exploit the dual nature of Col1A1 by disrupting its tumor-supportive feedback loop that supports tumor survival and immune evasion. α-SMA marks myofibroblast differentiation and is upregulated during tissue injury, fibrosis, and tumor desmoplasia^[49,50]^. It is a context-dependent marker with dual roles: α-SMA⁺ CAFs promote ECM stiffening and tumor progression, yet its transient expression is critical for wound healing and tissue repair^[51]^. In our study, PTT may benefit from this temporal and dynamic interplay, inducing a wound-like stromal response reflected by α-SMA upregulation without a concomitant increase in collagen synthesis. Taken together, these findings suggest a remodeling pattern that is more reparative than tumor-promoting.

High-temperature PTT increased innate immune populations, such as CD68⁺ myeloid/macrophage-lineage cells, consistent with early inflammatory recruitment following thermal injury^[52,53]^. However, the limited marker panel and early time point precluded assessment of activation state, functional polarization, antigen-presenting function, or antitumor activity^[54]^. In contrast, CD11c⁺ myeloid/dendritic-lineage cells showed a slight upward trend after PTT. Although CD11c is associated with dendritic and other myeloid-lineage populations^[55]^, additional markers such as MHC-II, CD80, CD86, CD206, and functional assays would be needed to define antigen-presenting function, activation state, polarization, or T cell priming capacity. Given that dendritic cell activation typically occurs beyond 5 hours, the modest increase observed here likely reflects early recruitment rather than full activation ^[56]^.

These observed patterns were further corroborated by Spearman correlations, with matrix-loosening features aligning with reduced stromal activation markers, including decreased Col1A1 and α-SMA, whereas vascular injury features aligned with increased CD68 signal. However, although immunofluorescence and histological analyses were performed with blinded, quantitative methods, they were based on a limited number of tumors for some groups (n = 1-7 per group). Thus, findings should be viewed as descriptive trends, with larger cohorts needed to validate and strengthen statistical comparisons.

At higher temperatures, PTT not only induces tumor cell death and stromal remodeling but may also destabilize tumor survival pathways. Heat shock proteins such as Hsp70 and Hsp90 are known to stabilize oncogenic drivers, including N-Myc in MYCN-amplified tumors, by protecting them from proteasomal degradation ^[57]^. At sufficiently high thermal doses, protein denaturation likely disrupts this protective interaction. This may be especially relevant in MYCN-driven tumors, and our data raise the possibility that higher-temperature PTT could overcome Hsp70-mediated stabilization of N-Myc, thus tipping the balance toward cell death and heightened susceptibility to CAR T cell-mediated cytotoxicity in MYCN-amplified tumors.

Recent evidence demonstrates that MYCN-driven neuroblastomas can evade CAR T cell therapy through tumor antigen downregulation and impaired T cell effector function^[34]^, supporting the idea that thermal stress may both destabilize MYCN-regulated survival pathways and mitigate MYCN-associated immune evasion. Collectively, these findings suggest that high-temperature PTT may improve combination therapy by promoting tumor death, disrupting cytoprotective pathways, and inducing acute immune-associated remodeling. However, therapeutic outcomes likely remain influenced by tumor metabolism, immune variability, and heterogeneous heat distribution. Distinct metabolic programs in MYCN-amplified versus non-amplified tumors (e.g., serine-glycine vs. mevalonate pathway) may further shape responses to thermal and immune stress ^[58,59]^. Future studies incorporating transcriptomic, epigenetic, and metabolic profiling, together with refined thermal and immune models, will be essential to identify biomarkers of responsiveness and optimize PTT-CAR T cell strategies across tumor subtypes.

An important aspect of this study is the use of clinically translatable PBNPs for localized photothermal ablation, evaluated here in a neuroblastoma model resistant to current immunotherapies. The use of a syngeneic, immunocompetent mouse model enabled assessment of tumor-immune dynamics not captured in immunodeficient systems and provided insight into how thermal injury intersects with CAR T cell activity in the context of an intact immune system. High-dose PTT produced local ablative tissue injury, including necrosis, hemorrhage, thrombosis, and wound-like stromal changes. While these effects are expected for an ablative thermal regimen, they require careful spatial control for translation. In this study, animals were monitored under IACUC-approved humane endpoint criteria. However, dedicated normal-tissue safety, wound-healing, and systemic inflammatory analyses were not performed and will be important in future translational studies.

Our findings indicate that higher thermal exposures beyond mild hyperthermia thresholds are compatible with B7-H3 CAR T cell combination therapy and may improve durability of tumor control. The capacity to drive durable regression through targeted heating and antigen-specific T cell therapy underscores the potential of this approach to address challenges in solid tumor immunotherapy.

Although spatially guided techniques were not used in the present study, this limitationthe is addressable using approaches previously developed by our group, including interstitial photothermal delivery with thermal measurements/modeling and ultrasound-guided PTT monitoring^[25,60]^. Incorporating intratumoral thermometry, interstitial light delivery, ultrasound feedback, and thermal modeling into future PTT-CAR T studies could improve heating precision, reduce variability at lower doses, and better define the relationship between intratumoral thermal fields, transitional remodeling zones, and CAR T combination efficacy. These methods would further align preclinical PTT-CAR T models with laser-based thermal therapy approaches already used clinically ^[61–63]^.

Future studies should directly assess CAR T cell abundance, spatial distribution, persistence, activation state, and cytotoxic function within treated tumors. Approaches to assess these effects include longitudinal cell tracking, spatial transcriptomics or spatial proteomics, multiplex imaging, flow cytometry, and ex vivo functional assays. These studies will be important to determine whether PTT-induced early remodeling alters CAR T cell localization, persistence, or effector function within the thermally conditioned tumor microenvironment. While the precise molecular pathways underlying these effects remain to be fully defined, our findings support a model in which PTT functions as a local tumor-conditioning modality that establishes a critical thermal threshold for TME remodeling and improved durability of CAR T combination therapy.

## 4. Conclusion

This study identifies thermal dose as a key design parameter for integrating Prussian blue nanoparticle-mediated photothermal therapy with B7-H3 CAR T cell therapy in solid tumors. Across in vitro neuroblastoma models, PBNP-PTT increases tumor cell susceptibility to CAR T cell-mediated cytotoxicity and modulates cytokine and cytolytic factor secretion. In an immunocompetent 9464D neuroblastoma model, PBNP-PTT induces tumor regression across treatment groups, but durable responses are restricted to high thermal-dose conditions. Under these conditions, B7-H3 CAR T cell administration increases the frequency of sustained tumor control compared with high-dose PTT alone, whereas lower thermal doses provide only transient benefit and do not support durable combination responses. Histological and multiplex immunofluorescence analyses further show that effective thermal dosing is associated with rapid stromal disruption, vascular injury, and changes in innate immune features within the tumor microenvironment. Together, these findings support a model in which PBNP-PTT functions as a localized tumor-conditioning strategy that establishes a thermal dose threshold associated with more durable tumor control after B7-H3 CAR T cell combination therapy.

## 5. Experimental Section/Methods

### PBMC isolation

Human whole blood was sourced from consenting and healthy donors and obtained from AllCells. Peripheral blood mononuclear cells were isolated by density gradient centrifugation and cryopreserved. Thawed PBMCs were cultured in RPMI-1640 (Cytiva), consisting of 10% FBS (Cytiva), 1% GlutaMAX™ (ThermoFisher) and 100 µg/mL penicillin-streptomycin (Corning). T cells were isolated with a negative selection Pan T cell Isolation Kit (Miltenyi) and cultured in the same PBMC basal media with recombinant IL-7 (10 ng/mL) and IL-15 (5 ng/mL) supplied by R&D.

### CAR construct synthesis

The B7-H3-targeting scFv was provided by Dr. Robbie Majzner (Stanford University and Boston Children’s). The scFv is humanized and based on the MacroGenics anti-B7-H3 antibody sequence used in enoblituzumab (MGA271), recognizing the same B7-H3 epitope. The CAR construct incorporated a CD28 costimulatory domain and CD3ζ signaling domain and was synthesized, and then cloned into the final plasmid backbone.

### Production of viral supernatant

Retroviral supernatant for the B7-H3 CAR was produced through transient transfection of 293T cells with the anti-B7-H3 CAR plasmid, RD114 envelope, and PeqPam3 packaging plasmid. Vectors were transfected into 293T cells using GeneJuice Transfection Reagent (Sigma-Aldrich). At 48 and 72 h following transfection, supernatants containing viral particles were collected. Viral particles were purified from supernatants by centrifugation at 1500 x g for 10 minutes, filtered with a 0.45 μM PVDF syringe filter (MilliporeSigma), and subsequently frozen at -80 °C.

### Human B7-H3 CAR T cell transduction

T cells were isolated with a negative selection Pan T cell Isolation Kit (Miltenyi) and cultured in complete RPMI medium with recombinant IL-7 (10 ng/mL) and IL-15 (5 ng/mL) supplied by R&D. Following isolation, T cells were activated by culture for 2 days in the presence of CD3 (clone OKT3, ThermoFisher) and CD28 (clone NA/LE, BD Biosciences). Retroviral supernatants were thawed, added to non-tissue culture treated, 60 µg/mL Retronectin-coated plates (Takara Bio), and centrifuged at 2000 x g for 2 hours at 32 °C. Viral supernatants were removed following centrifugation, and T cells were added to the virus-coated plate and spun at 2000 x g for 5 minutes at 32 °C. T cells were expanded for 2 days before they were replated onto tissue-culture treated plates with IL-7 (10 ng/mL) and IL-15 (5 ng/mL) for 12-14 days.

### Human T cell phenotyping

CAR expression was also evaluated by flow cytometry. Recombinant Human B7-H3 Fc Chimera Protein (R&D) was fluorescently labeled with DyLight 650 Microscale Antibody Labeling Kit (ThermoFisher) according to the manufacturer’s instructions. CAR T cells were stained with Zombie Green Fixable Viability Dye (BioLegend), followed by the fluorophore-labeled B7-H3, CD3 (PerCP, clone HIT3a, BioLegend), CD4 (PE-Cy7, clone RM4-5, BioLegend), and CD8 (APC-Cy7, clone SK1, BioLegend). All staining was performed in FACS buffer (PBS + 2% BSA). Flow cytometry was performed using either a BD Biosciences Celesta Cell Analyzer or a Beckman Coulter CytoFLEX S. Data were analyzed by FlowJo v10.10.

### Prussian blue nanoparticle (PBNP) synthesis

PBNPs were synthesized using a previously reported method^[14,20,64]^. Briefly, 10 mM FeCl₃·6H₂O and 10 mM K₄[Fe(CN)₆]·3H₂O solutions containing 5 mM citric acid were mixed dropwise at 60 °C under stirring (400-600 rpm). After 5 min at RT, particles were isolated by centrifugation (10,000 × g, 15 min) using acetone/water washes, resuspended by microtip sonication (40% amplitude, 30 s), and rinsed three times. Final suspensions were stored in DI water. Particle concentration was determined by oven drying (80 °C) and absorbance at 680 nm (SpectraMax). Size (hydrodynamic diameter) and surface charge (zeta potential) were measured by dynamic light scattering (Zetasizer Nano ZS, Malvern). The PBNP formulation used in this study was synthesized using methods established and characterized in prior studies from our group, including assessment of morphology, optical absorbance, colloidal properties, photothermal conversion, biodistribution, and biocompatibility ^[14,20,64]^. In the present study, particle concentration, hydrodynamic diameter, zeta potential, and reproducible laser power-dependent heating profiles were used to confirm functional consistency of PBNP-mediated photothermal dosing. Dedicated batch-to-batch characterization, intratumoral retention, and biodistribution analyses were not repeated for the therapeutic cohorts in this study.

### In vitro photothermal therapy (PTT)

To administer PTT, PBNPs were added to suspensions of 5 x 10^6^ tumor cells at a final concentration of 0.15 mg/ml. A near infrared (NIR), 808 nm wavelength laser (Laserglow Technologies; spot size of 5mm x 8 mm) was shone onto the nanoparticle suspensions at laser powers of 0.5 W, 0.75 W, 1.0 W, or 1.5 W. Laser output was confirmed using a power meter (PM100D, Thorlabs). The temperatures of the suspensions were captured every minute for 10 min using a thermal camera (FLIR E5-XT). Untreated tumor cells, tumor cells treated with PBNPs (at 0.15 mg/mL), and tumor cells treated with the laser (1.5 W laser; no nanoparticles) were used as controls. The thermal doses administered were calculated and represented as the logarithm of the cumulative equivalent min at 43°C (log(CEM43)), as previously described^[65]^. Briefly, the formula ∑CEM43°C = Δt × R^(43-T)^ was used, where Δt is the time interval, T is the average temperature during that time interval, and R is a constant with a value of 0.25 for T <43°C and 0.5 for T >43°C.

### T cell – tumor cell coculture studies

Tumor cells were treated with PTT as described above, and subsequently seeded along with naïve tumor cells in 96-well plates at a concentration of 4 x 10^4^ cells/well to adhere. Following an hour of incubation, either non-transduced or CAR T cells were added to the culture. Wells containing media or tumor cells only (naïve and PTT) were used as controls to determine the absorbance corresponding to background and no T-cell killing. The coculture was incubated overnight at 37 °C without the addition of exogenous cytokines. The following day, the T cells were gently removed to avoid detaching the tumor cells, and the tetrazolium compound [3-(4,5-dimethylthiazol-2-yl)-5-(3-carboxymethoxyphenyl)-2-(4-sulfophenyl)-2H-tetrazolium, inner salt; MTS] (Promega) diluted in media was added. Following a two-hour incubation at 37 °C, plates were removed and absorbance was measured at 490 nm using a SpectraMax microplate reader (Molecular Devices). An additional reading was also taken at 650 nm to eliminate background absorbance. The percentage of live tumor cells was calculated using the following formula:

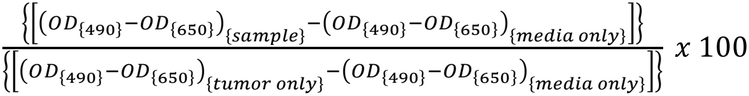

The values of cocultured samples were normalized to their respective treatment.

### Cytokine profile analysis

Cytokine concentrations were quantified from the supernatants of the coculture studies listed above using the LEGENDplex™ Human CD8/NK Panel (7-plex) (BioLegend). The assay was performed according to manufacturer’s instructions. Data were acquired on the Beckman Coulter CytoFLEX S and analyzed with the BioLegend LEGENDplex Data Analysis Software Suite. Normalized cytokine concentrations were calculated based on viability-corrected cell counts to account for treatment-associated cell death.

### Animal studies

All procedures were approved by the George Washington University IACUC (protocol #A2023-083) and conducted in accordance with ethical regulations. C57BL/6 mice (5 weeks old; Jackson Laboratory) were implanted subcutaneously with 9464D neuroblastoma cells: 1 × 10^6^ in 50 µL serum-free DMEM (Gibco) mixed 1:1 with 50 µL Matrigel High Concentration Matrix (Corning). The 9464D line, derived from TH-MYCN transgenic mice^[36,66]^ (obtained from the Pediatric Oncology Branch, NIH), was cultured in DMEM supplemented with 10% FBS (R&D), 1% nonessential amino acids (Gibco), 0.5% antibiotic/antimycotic (Gibco), and 0.05% β-mercaptoethanol (ThermoFisher).

### Murine CAR T cell construct and retrovirus production

Second-generation murine B7-H3-specific CARs were engineered with the scFv from monoclonal antibody m276, a CD28 transmembrane and costimulatory domain, and a modified CD3ζ signaling domain (CD28tmCD28.mutζ). A truncated CAR lacking signaling domains was used as a control. Retroviral particles were produced by transfecting HEK293T cells with the CAR plasmid and packaging plasmids Peq-Pam and VSVG, followed by transduction of GPE-86 packaging cells in the presence of polybrene (8 μg/mL, MilliporeSigma). CAR⁺ GPE-86 cells were isolated by FACS (Alexa Fluor 647 anti-human IgG F(ab′)₂, Jackson ImmunoResearch) to generate producer lines, and viral supernatant was collected at 48-72 h in IMDM + 10% FBS + 1% GlutaMAX.

### Transduction of murine T cells

CD3⁺ T cells were isolated from splenocytes of 6-8-week-old C57BL/6J Thy1.1 mice (strain 000406, Jackson Laboratory) using Pan T cell Isolation Kit II (Miltenyi). Cells were activated with plate-bound anti-CD3 (clone 553057, BD Biosciences) and anti-CD28 (clone 553294, BD Biosciences) in medium containing IL-2 (50 U/mL, Peprotech) for 48 h, then transduced with retroviral particles on RetroNectin-coated plates (60 µg/mL, Takara). Transduced cells were harvested after 48 h and expanded in IL-2 (50 U/mL), IL-7 (10 ng/mL), and IL-15 (5 ng/mL, Peprotech) until day 7. CAR expression was assessed by flow cytometry on days 3-5, and all functional experiments were performed on day 7 post-transduction.

### Murine T cell phenotyping

Live cells were identified using LIVE/DEAD Fixable Aqua (ThermoFisher). CAR expression was measured with Alexa Fluor 647 AffiniPure F(ab′)₂ Fragment Goat Anti-Human IgG (Jackson ImmunoResearch), with non-transduced cells as controls. CD4⁺ and CD8⁺ subsets were identified with anti-mouse CD4 (APC-Cy7, clone GK1.5, BD Pharmingen) and anti-mouse CD8a (FITC clone 53-6.7, BD Pharmingen). Memory subsets were defined by anti-mouse CD44 (PE, clone IM7, BD Pharmingen) and anti-mouse CD62L (PerCP-Cy5.5, clone MEL-14, BD Pharmingen).

### In vivo PTT and CAR T cell treatment

When 9464D tumors reached ∼5 mm (44-60 mm^3^), mice were randomized into nine treatment groups. Animals were anesthetized with 2-5% isoflurane, shaved, and treated with depilatory cream. Intratumoral injections of PBNPs (100 µL, 1 mg/mL) or PBS (control) were administered, followed by irradiation with an 808 nm NIR laser for 10 min (PTT groups). Tumor surface temperatures were recorded every minute using the FLIR thermal camera described above, and laser power was adjusted to maintain the specified temperature range. Thermal doses were calculated as described above. One day post-PTT, mice received intratumoral injections of B7-H3 CAR T cells (5 × 10^6^ in 100 µL serum-free RPMI) except for the staggered combination treatment group (PTT + B7-H3^staggered^), in which CAR T cells were administered 10 days after PTT. Tumor growth was measured two to three times per week with digital calipers, and volume calculated as V = ½ (Length × Width^2^) until humane endpoint. Humane endpoint criteria were defined as tumor volume ≥2000 mm³, any single tumor dimension >20 mm, tumor ulceration, >20% body weight loss, hunched posture, lethargy, or other signs of distress, at which point animals were humanely euthanized.

### Histological analysis

Post-treatment, the tumors were excised, fixed in 10% neutral-buffered formalin overnight, and transferred to 70% ethanol. Samples were processed by HistoWiz Inc. for paraffin embedding, sectioning, staining, and imaging. Histological evaluation was performed by a board-certified pathologist.

### Immunofluorescence staining

Multiplex immunofluorescence (mIF) with tyramide signal amplification was performed by HistoWiz Inc. on tumor sections. Primary antibodies (Cell Signaling Technology) included CD3ε (clone E4T1B), CD8α (clone D4W2Z), Col1A1 (clone E8F4L), α-SMA (clone 1A4), PDGFRα (clone D1E1E), CD68 (clone E3O7V), and CD11c (clone D1V9Y). Whole-slide imaging was acquired on the Vectra® Polaris™ system (Akoya Biosciences) with autofluorescence subtraction and image optimization. Spatial analysis and quantification of immune and stromal features were conducted in QuPath (University of Edinburgh). Quantification was performed across annotated whole tumor and stromal regions from available sections. Sample availability varied by treatment cohort, with n = 1–7 mice per group for mIF analyses.

### Statistical analysis

Statistical analyses were performed in GraphPad Prism v10.5.0. One-way ANOVA compared PTT treatment groups, and unpaired two-tailed t tests analyzed cytotoxicity assays. Synergy was assessed using the Highest Single Agent (HSA) and the Bliss independence model. Survival curves were compared by log-rank (Mantel-Cox) test. Associations between thermal dose and survival were evaluated by linear regression and Pearson correlation. Significance was defined as p < 0.05 (*p < 0.05; **p < 0.01; ***p < 0.001; ****p < 0.0001).

## Acknowledgements

We thank Dr. Julie Feldstein for histology review and interpretation, Dr. Gregory Cresswell for flow cytometry guidance, and Dr. Stephanie Gomez for viral transduction support. We acknowledge Dr. Robbie Majzner for providing the B7-H3-targeting scFv. We acknowledge the George Washington University (GW) Office of Animal Research for animal care and compliance support, and the Institute for Biomedical Sciences at GW for graduate training support (SJC, SJ). Flow cytometry core support was provided by the GW Cancer Center and School of Medicine and Health Sciences.

## Data Availability Statement

The data that support the findings of this study are available from the corresponding author upon reasonable request. Source data underlying all main and supporting figures are provided with this paper. Any additional data generated during this study are included in the Supporting Information document or are available from the corresponding author upon reasonable request.

## Author Contributions

**Conceptualization** – SJC, CMB, RF; **Data curation** – SJC, SY, DH, CMB, RF; **Formal analysis** – SJC, SY, ZY, EES, CMB, DH, RF; **Funding acquisition** – CMB, RF; **Investigation** – SJC, SY, ZY, GEO, RVP, SVJ, KC, EES; **Methodology** – SJC, SY, ZY, GEO, RVP, SVJ, KC, EES, DH, CMB, RF; **Project administration** – CMB, RF; **Resources** – DH, CMB, RF; **Software** – SJC; **Supervision** – EES, DH, CMB, RF; **Validation** – EES, DH, CMB, RF; **Visualization** – SJC, CMB, RF; **Writing – original draft** – SJC, CMB, RF; **Writing – review & editing** – SJC, SY, ZY, GEO, RVP, SVJ, KC, EES, DH, CMB, RF

## Ethics approval and consent to participate, Consent for publication: Not applicable

### Declaration of Generative AI and AI-Assisted Technologies

During preparation of this manuscript, the authors used ChatGPT, Claude, and Microsoft Copilot for language editing and manuscript refinement. A generative AI image tool was also used to assist with drafting the Table of Contents figure. All AI-assisted content was subsequently reviewed and edited by the authors, who take full responsibility for the final content of the manuscript. No generative AI tools were used to generate experimental data or perform primary data analysis.

Received: ((will be filled in by the editorial staff))

Revised: ((will be filled in by the editorial staff))

Published online: ((will be filled in by the editorial staff))

## References

[1] K. Newick, E. Moon, S. M. Albelda, Molecular Therapy - Oncolytics 2016, 3, DOI 10.1038/mto.2016.6.

[2] L. T. Tony, A. Stabile, M. P. Schauer, M. Hudecek, J. Weber, Transfus Med Hemother 2025, 52, 96.

[3] K. M. Cappell, J. N. Kochenderfer, Nat Rev Clin Oncol 2023, 20, 359.

[4] V. M. Qin, N. M. Haynes, C. D’Souza, P. J. Neeson, J. J. Zhu, Front Immunol 2022, 12, 813832.

[5] A. X. Wang, X. J. Ong, C. D’Souza, P. J. Neeson, J. J. Zhu, Front Immunol 2023, 14, 1140541.

[6] R. Grosser, L. Cherkassky, N. Chintala, P. S. Adusumilli, Cancer Cell 2019, 36, 471.

[7] U. Uslu, S. Castelli, C. H. June, Cancer Cell 2024, 42, 1319.

[8] M. Al-Haideri, S. B. Tondok, S. H. Safa, A. H. maleki, S. Rostami, A. T. Jalil, M. E. Al-Gazally, F. Alsaikhan, J. A. Rizaev, T. A. M. Mohammad, et al., Cancer Cell International 2022, 22, 365.

[9] X. Xu, H. Lu, R. Lee, Front. Bioeng. Biotechnol. 2020, 8, DOI 10.3389/fbioe.2020.00488.

[10] D. F. Thompson, C. O. Church, Pharmacotherapy: The Journal of Human Pharmacology and Drug Therapy 2001, 21, 1364.

[11] FDA https://www.fda.gov/drugs/bioterrorism-and-drug-preparedness/fda-approves-first-new-drug-application-treatment-radiation-contamination-due-cesium-or-thallium 2023.

[12] J. Cano-Mejia, R. A. Burga, E. E. Sweeney, J. P. Fisher, C. M. Bollard, A. D. Sandler, C. R. Y. Cruz, R. Fernandes, Nanomedicine: Nanotechnology, Biology and Medicine 2017, 13, 771.

[13] A.-M. Marina, K.-J. Jaime, M. Juan Manuel, C. Rios, L.-N. Francisco, Journal of Orphan Drugs: Research and Reviews 2012, 2, 13.

[14] E. E. Sweeney, R. A. Burga, C. Li, Y. Zhu, R. Fernandes, Sci Rep 2016, 6, 37035.

[15] P. B. Balakrishnan, D. K. Ledezma, J. Cano-Mejia, J. Andricovich, E. Palmer, V. A. Patel, P. S. Latham, E. S. Yvon, A. Villagra, R. Fernandes, et al., Nano Res. 2021, DOI 10.1007/s12274-021-3813-1.

[16] N. F. Bonan, D. K. Ledezma, M. A. Tovar, P. B. Balakrishnan, R. Fernandes, Nanomaterials 2022, 12, 2645.

[17] G. Fu, W. Liu, S. Feng, X. Yue, Chem. Commun. 2012, 48, 11567.

[18] L. Cheng, H. Gong, W. Zhu, J. Liu, X. Wang, G. Liu, Z. Liu, Biomaterials 2014, 35, 9844.

[19] P. Xue, K. K. Y. Cheong, Y. Wu, Y. Kang, Colloids and Surfaces B: Biointerfaces 2015, 125, 277.

[20] E. E. Sweeney, J. Cano-Mejia, R. Fernandes, Small 2018, 14, 1800678.

[21] J. Cano-Mejia, A. Shukla, D. K. Ledezma, E. Palmer, A. Villagra, R. Fernandes, Translational Oncology 2020, 13, 100823.

[22] A. Shukla, J. Cano-Mejia, J. Andricovich, R. A. Burga, E. E. Sweeney, R. Fernandes, Advanced NanoBiomed Research 2021, 1, 2100021.

[23] P. B. Balakrishnan, E. E. Sweeney, A. S. Ramanujam, R. Fernandes, Int J Hyperthermia 2020, 37, 34.

[24] J. A. Medina, D. K. Ledezma, J. Ghofrani, J. Chen, S. J. Chin, P. B. Balakrishnan, N. H. Lee, E. E. Sweeney, R. Fernandes, Nanomedicine 2024, 19, 2049.

[25] D. K. Ledezma, P. B. Balakrishnan, A. Shukla, J. A. Medina, J. Chen, E. Oakley, C. M. Bollard, G. Shafirstein, M. Miscuglio, R. Fernandes, Advanced Healthcare Materials 2022, 11, 2201084.

[26] P. Sekhri, D. K. Ledezma, A. Shukla, E. E. Sweeney, R. Fernandes, Cancers 2022, 14, 1447.

[27] E. E. Sweeney, P. Sekhri, N. Muniraj, J. Chen, S. Feng, J. Terao, S. J. Chin, D. E. Schmidt, C. M. Bollard, C. R. Y. Cruz, et al., Bioengineering & Translational Medicine 2024, 9, e10639.

[28] E. E. Sweeney, P. Sekhri, D. Telaraja, J. Chen, S. J. Chin, K. B. Chiappinelli, C. E. Sanchez, C. M. Bollard, C. R. Y. Cruz, R. Fernandes, Cytotherapy 2023, 25, 718.

[29] Q. Chen, Q. Hu, E. Dukhovlinova, G. Chen, S. Ahn, C. Wang, F. S. Ligler, G. Dotti, Z. Gu, Adv Mater 2019, 31, e1900192.

[30] D. V. R. Prasad, T. Nguyen, Z. Li, Y. Yang, J. Duong, Y. Wang, C. Dong, The Journal of Immunology 2004, 173, 2500.

[31] V. Vigdorovich, U. A. Ramagopal, E. Lázár-Molnár, E. Sylvestre, J. S. Lee, K. A. Hofmeyer, X. Zang, S. G. Nathenson, S. C. Almo, Structure 2013, 21, 707.

[32] E. Picarda, K. C. Ohaegbulam, X. Zang, Clinical Cancer Research 2016, 22, 3425.

[33] R. G. Majzner, J. L. Theruvath, A. Nellan, S. Heitzeneder, Y. Cui, C. W. Mount, S. P. Rietberg, M. H. Linde, P. Xu, C. Rota, et al., Clin Cancer Res 2019, 25, 2560.

[34] L. Grunewald, L. Andersch, K. Helmsauer, S. Schwiebert, A. Klaus, A. G. Henssen, T. Straka, M. Lodrini, S. G. Wicha, S. Fuchs, et al., Pharmacological Research 2025, 212, 107608.

[35] E. R. Webb, S. Lanati, C. Wareham, A. Easton, S. N. Dunn, T. Inzhelevskaya, F. M. Sadler, S. James, M. Ashton-Key, M. S. Cragg, et al., Sci Rep 2020, 10, 16695.

[36] W. A. Weiss, K. Aldape, G. Mohapatra, B. G. Feuerstein, J. M. Bishop, EMBO J 1997, 16, 2985.

[37] J. Voeller, A. K. Erbe, J. Slowinski, K. Rasmussen, P. M. Carlson, A. Hoefges, S. VandenHeuvel, A. Stuckwisch, X. Wang, S. D. Gillies, et al., Journal for ImmunoTherapy of Cancer 2019, 7, 344.

[38] L. Andour, S. C. Hagenaars, B. Gregus, A. M. Tőkes, Z. Karancsi, R. A. E. M. Tollenaar, J. R. Kroep, J. Kulka, W. E. Mesker, Virchows Arch 2025, 486, 427.

[39] J. L. Connolly, S. J. Schnitt, H. H. Wang, J. A. Longtine, A. Dvorak, H. F. Dvorak, in Holland-Frei Cancer Medicine. 6th *Edition*, BC Decker, 2003.

[40] E. Lou, V. Clemente, M. Grube, A. Svedbom, A. C. Nelson, F. Blome, A. Staebler, S. Kommoss, M. Bazzaro, JAMA Network Open 2024, 7, e240407.

[41] S. Kakarla, K. K. Chow, M. Mata, D. R. Shaffer, X.-T. Song, M.-F. Wu, H. Liu, L. L. Wang, D. R. Rowley, K. Pfizenmaier, et al., Molecular Therapy 2013, 21, 1611.

[42] A. Khan, T. M. Heikrujam, R. J. Brentjens, JCO 2025, 43, 2541.

[43] X. Xu, W. Zhao, Z. Yue, M. Qin, M. Jin, L.-J. Chang, X. Ma, Pediatric Investigation 2020, 4, 55.

[44] C. L. Brace, Current Problems in Diagnostic Radiology 2009, 38, 135.

[45] E. M. Knavel, C. L. Brace, Techniques in Vascular and Interventional Radiology 2013, 16, 192.

[46] X. Li, X. Sun, C. Kan, B. Chen, N. Qu, N. Hou, Y. Liu, F. Han, Pathology - Research and Practice 2022, 236, 154013.

[47] M. Yamauchi, T. H. Barker, D. L. Gibbons, J. M. Kurie, J Clin Invest 2018, 128, 16.

[48] W. Cao, Y. Feng, Biological Research 2019, 52, 52.

[49] B. Hinz, G. Celetta, J. J. Tomasek, G. Gabbiani, C. Chaponnier, Mol Biol Cell 2001, 12, 2730.

[50] M. Sinn, C. Denkert, J. K. Striefler, U. Pelzer, J. M. Stieler, M. Bahra, P. Lohneis, B. Dörken, H. Oettle, H. Riess, et al., Br J Cancer 2014, 111, 1917.

[51] I. Darby, O. Skalli, G. Gabbiani, Lab Invest 1990, 63, 21.

[52] A. Pizzolla, K. A. Gelderman, M. Hultqvist, M. Vestberg, K. Gustafsson, R. Mattsson, R. Holmdahl, Eur J Immunol 2011, 41, 403.

[53] R. R. S. Packard, E. Maganto-García, I. Gotsman, I. Tabas, P. Libby, A. H. Lichtman, Circ Res 2008, 103, 965.

[54] T. D. Smith, M. J. Tse, E. L. Read, W. F. Liu, Int Bio (Cam) 2016, 8, 946.

[55] M. K. Kim, J. Kim, RSC Adv 2019, 9, 11230.

[56] P. Poženel, K. Zajc, U. Švajger, J Transl Med 2024, 22, 541.

[57] P. Xu, J. C. Yang, B. Chen, S. Ning, X. Zhang, L. Wang, C. Nip, Y. Shen, O. T. Johnson, G. Grigorean, et al., Nat Commun 2024, 15, 6626.

[58] M. Bansal, A. Gupta, H.-F. Ding, Cancers (Basel) 2022, 14, 4113.

[59] D. L. Nile, C. Rae, D. J. Walker, J. C. Waddington, I. Vincent, K. Burgess, M. N. Gaze, R. J. Mairs, A. J. Chalmers, Cancer Metab 2021, 9, 24.

[60] G. E. Olsson, R. V. Patil, S. J. Chin, K. N. Rus, E. E. Sweeney, K. V. Sharma, R. Fernandes, Bioengineering & Translational Medicine 2025, 10, e10749.

[61] U. Salem, V. A. Kumar, J. E. Madewell, D. F. Schomer, D. C. de Almeida Bastos, P. O. Zinn, J. S. Weinberg, G. Rao, S. S. Prabhu, R. R. Colen, Cancer Imaging 2019, 19, 65.

[62] S. W. Guadix, A. Pandey, C. Gundlach, M. Walsh, N. S. Moss, M. M. Souweidane, J Neurosurg Case Lessons 2024, 7, CASE23595.

[63] L. K. Swartz, K. G. Holste, M. M. Kim, A. Morikawa, J. Heth, The Oncologist 2019, 24, e1467.

[64] H. A. Hoffman, L. Chakrabarti, M. F. Dumont, A. D. Sandler, R. Fernandes, RSC Adv. 2014, 4, 29729.

[65] S. A. Sapareto, W. C. Dewey, International Journal of Radiation Oncology, Biology, Physics 1984, 10, 787.

[66] M. Kroesen, I. C. Brok, D. Reijnen, M. A. van Hout-Kuijer, I. S. Zeelenberg, M. H. Den Brok, P. M. Hoogerbrugge, G. J. Adema, Cancer Immunol Immunother 2015, 64, 563.

