## Supporting Information for "Prussian blue nanoparticle-mediated photothermal therapy defines a thermal dose threshold for durable tumor control with B7-H3 CAR T cells"

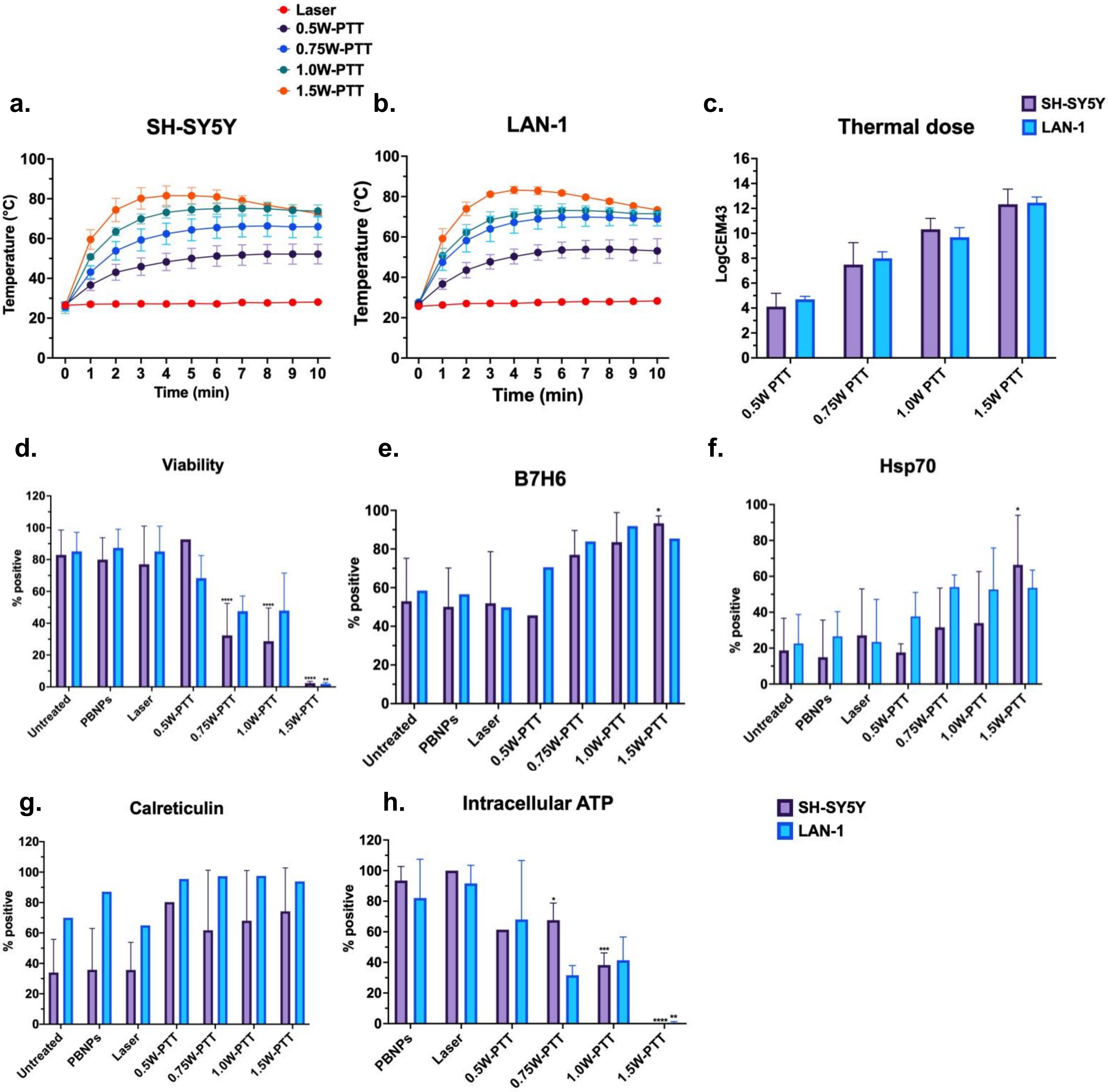


**Figure S1. PBNP-PTT induces cell death and contributes to early acting, immunomodulatory effects on neuroblastoma and other tumor cell lines.** a-b. SH-SY5Y (n = 5) and LAN-1 (n = 2) cells were treated with 0.15 mg/mL of PBNPs and irradiated at varying laser powers. Temperature was recorded every minute for ten minutes using a thermal camera (a,b), and thermal dose was calculated in $\log(\Sigma CEM43)$ units (c). d. Cell viability was measured by flow cytometry 24 hours post-PTT treatment. e–h. Flow cytometry was used to assess surface expression of B7-H6 (e), HSP70 (f), calreticulin (g), and intracellular ATP levels (h). Laser = cells irradiated with laser only; PBNP = cells treated with PBNPs but not irradiated; all other conditions received both PBNPs and laser at the indicated powers. Data are shown as mean ± SD. Y-axes extend beyond 100% to display SD; values above 100% reflect variability and are not biologically interpretable. A one-way ANOVA was used to test for significance. *$p < 0.05$; **$p < 0.01$; ***$p < 0.001$; ****$p < 0.0001$.

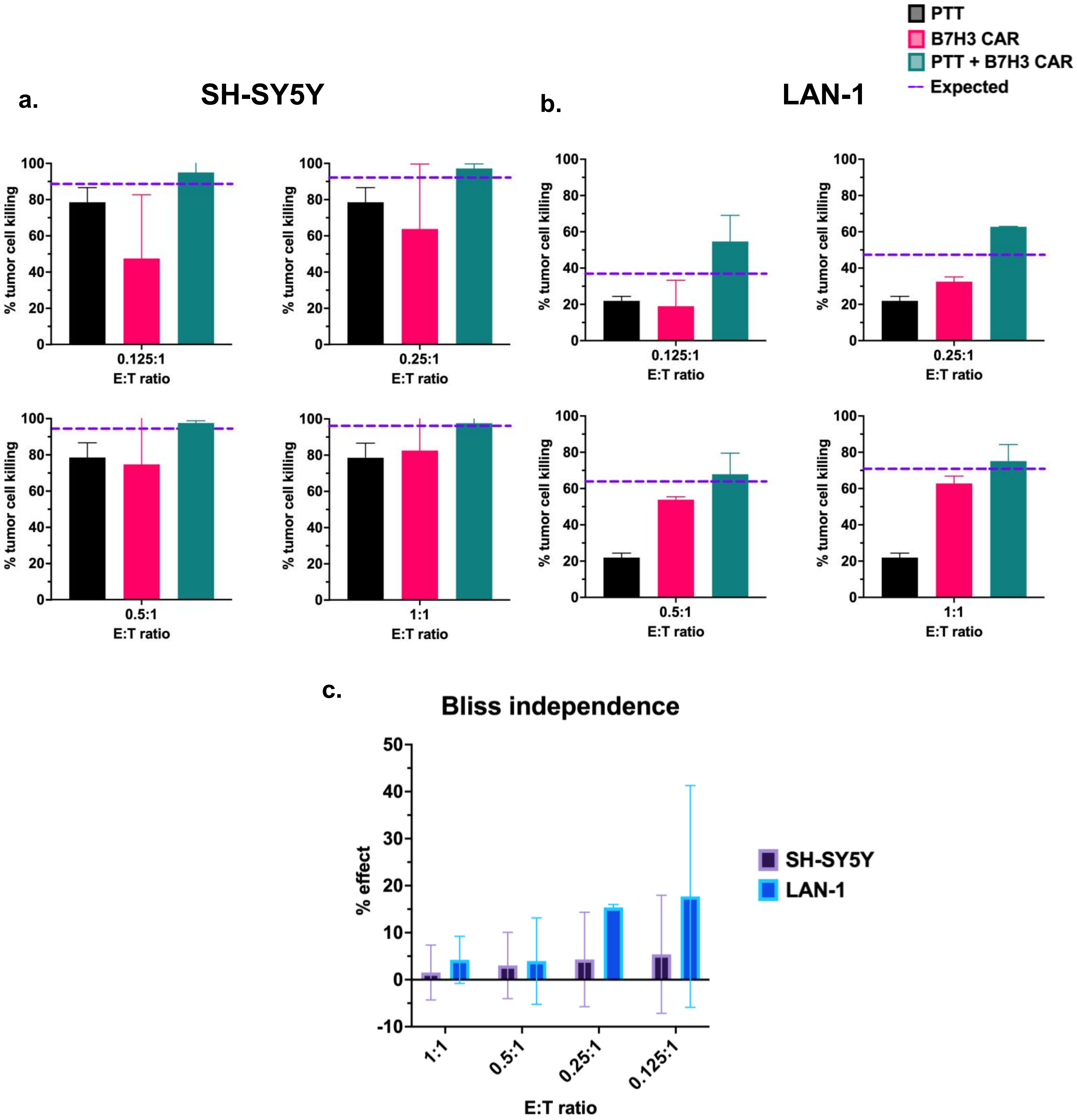


**Figure S2. Combination of PBNP-PTT and B7H3 CAR T cells yields supra-additive cytotoxicity against neuroblastoma.** a-b. SH-SY5Y and LAN-1 cells are treated with PTT, allowed to adhere, and are subsequently co-incubated with non-transduced and B7-H3 CAR T cells at varying effector-to-target (E:T) ratios. T cells are gently removed 24 hours later and the viability of the remaining tumor cells is detected using the 3-(4,5-dimethylthiazol-2-yl)−5-(3-carboxymethoxyphenyl)−2-(4-sulfophenyl)−2H-tetrazolium (MTS) assay. The percentage of live tumor cells was calculated using the following formula: [(Absorbance of sample-Absorbance of media only)/(Absorbance of tumor only - Absorbance of media only)] ×100. $\text{Viability}_{\text{expected}}$ for the combination is calculated as ($\text{Viability}_{\text{PTT}} \times \text{Viability}_{\text{CAR}}$) / 100. Combination effect is calculated using the Bliss Independence reference model, providing a comparative assessment of synergy based on independent drug action using the same co-culture viability datasets presented in Figure 3. Effect (Inhibition) = 1- Viability. c. Synergy scores were calculated by subtracting the expected effect from the observed effect of the combination. Synergy values > 0 are classified as synergistic. The HSA and Bliss analyses were performed using the same underlying coculture viability dataset to compare combination effects under two reference models.

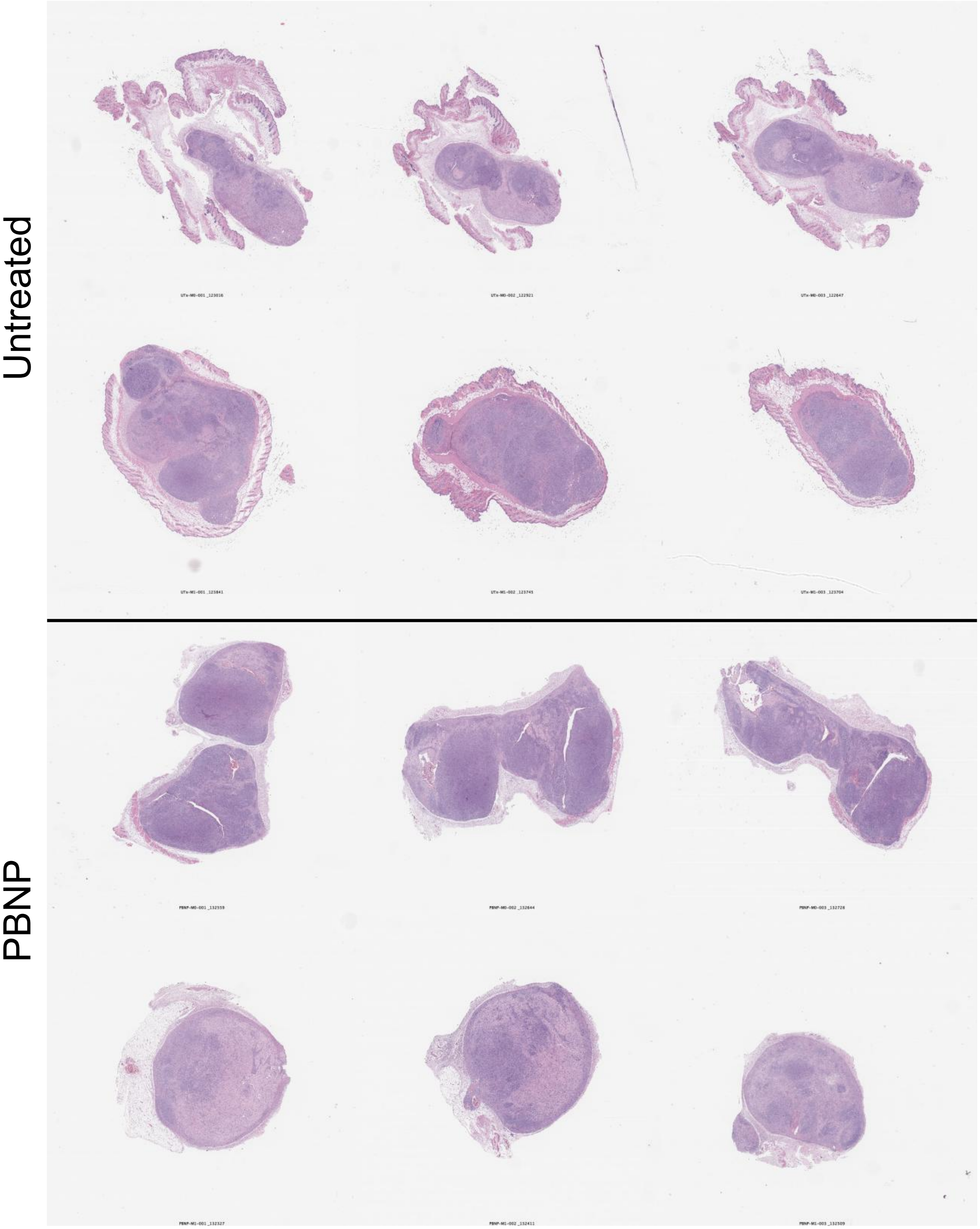


**Figure S3. Whole-slide H&E images of tumors following PTT. W**hole-slide hematoxylin and eosin (H&E) sections of tumors collected 5 h after treatment across PTT thermal dose groups. Each row represents an individual tumor, displayed as three serial sections taken at 0 µm.

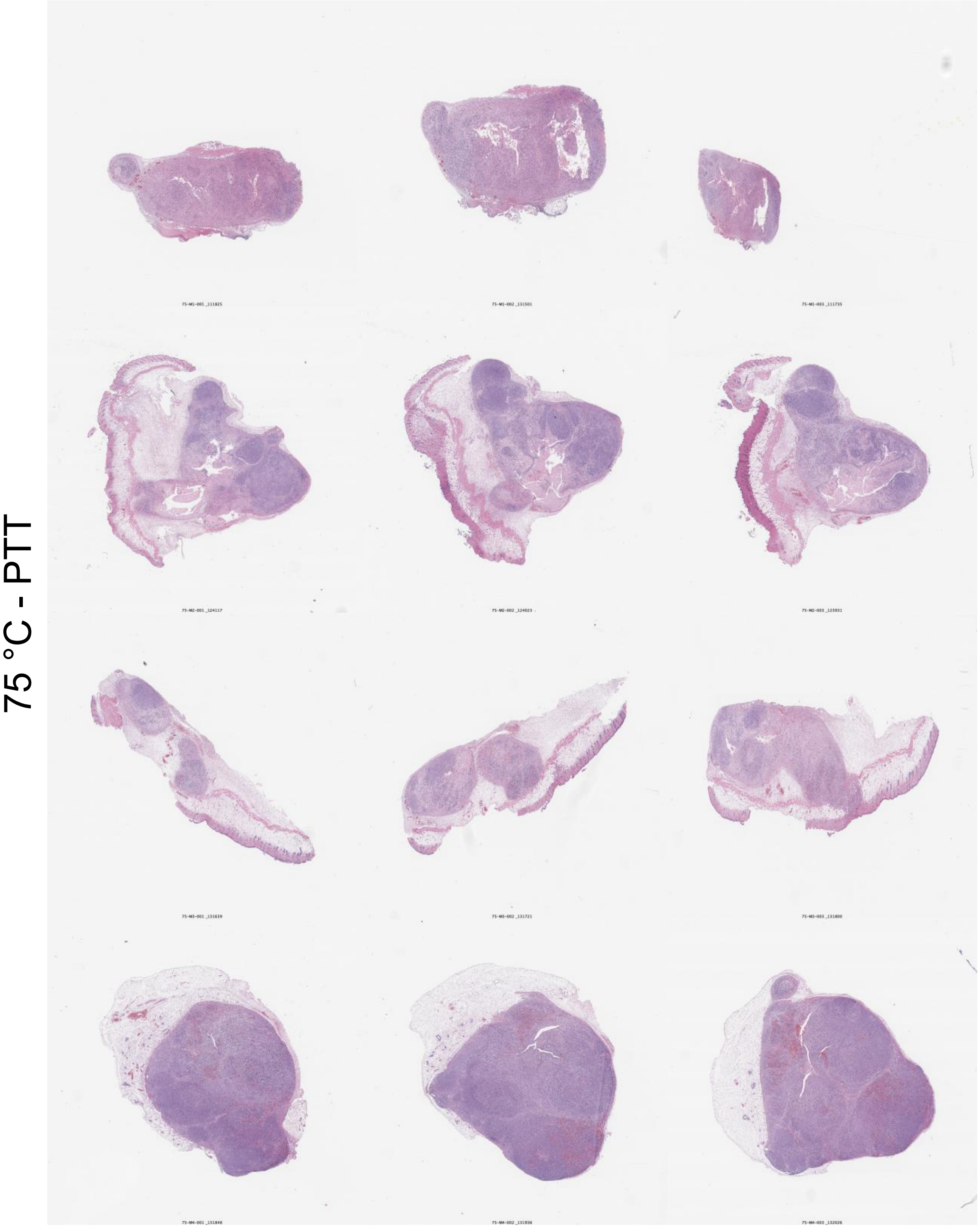



**Figure S3. Whole-slide H&E images of tumors following PTT. W**hole-slide hematoxylin and eosin (H&E) sections of tumors collected 5 h after treatment across PTT thermal dose groups. Each row represents an individual tumor, displayed as three serial sections taken at 0 µm.

95 °C - PTT

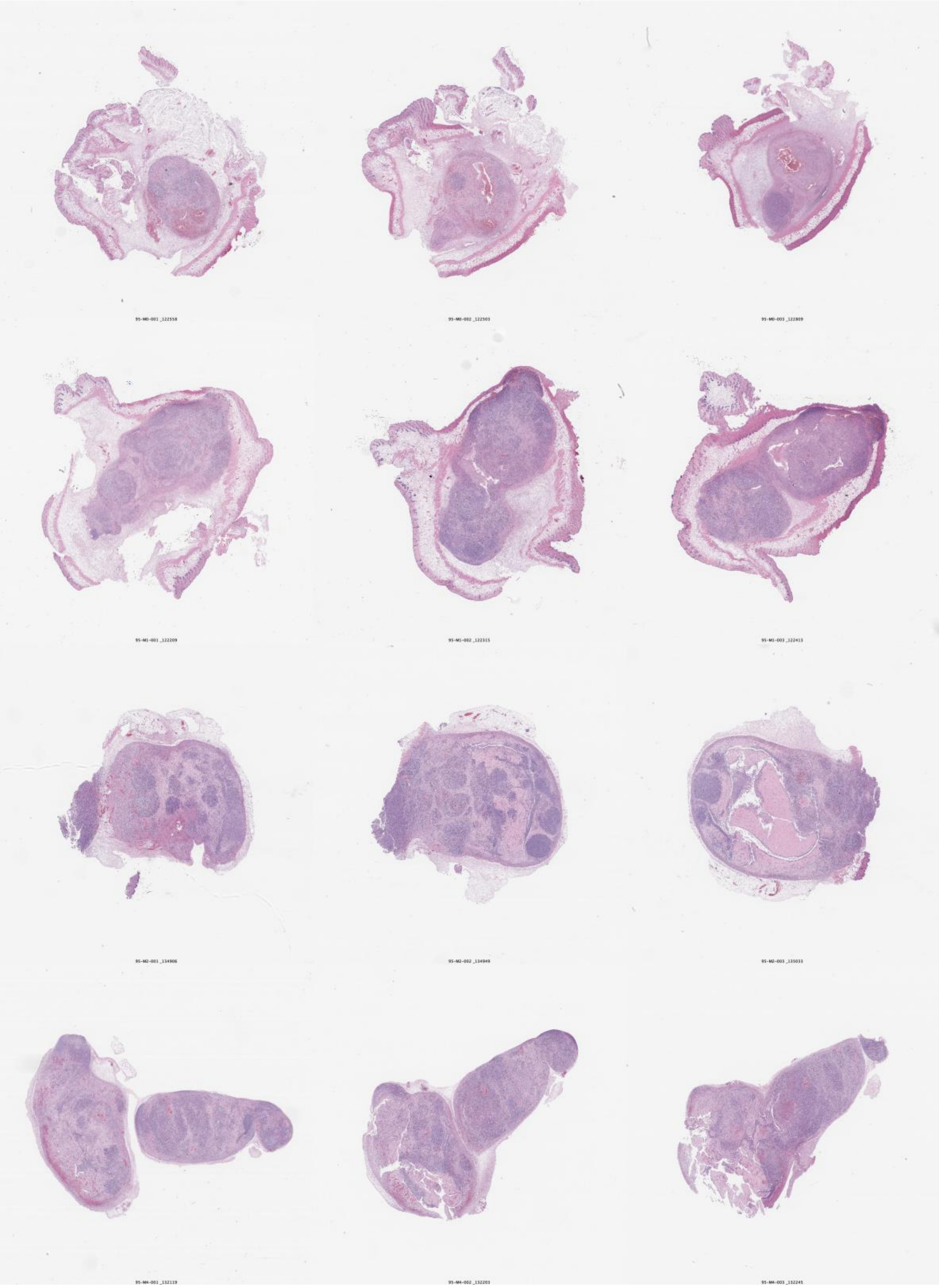


**Figure S3. Whole-slide H&E images of tumors following PTT. W**hole-slide hematoxylin and eosin (H&E) sections of tumors collected 5 h after treatment across PTT thermal dose groups. Each row represents an individual tumor, displayed as three serial sections taken at 0 µm.

110 °C - PTT

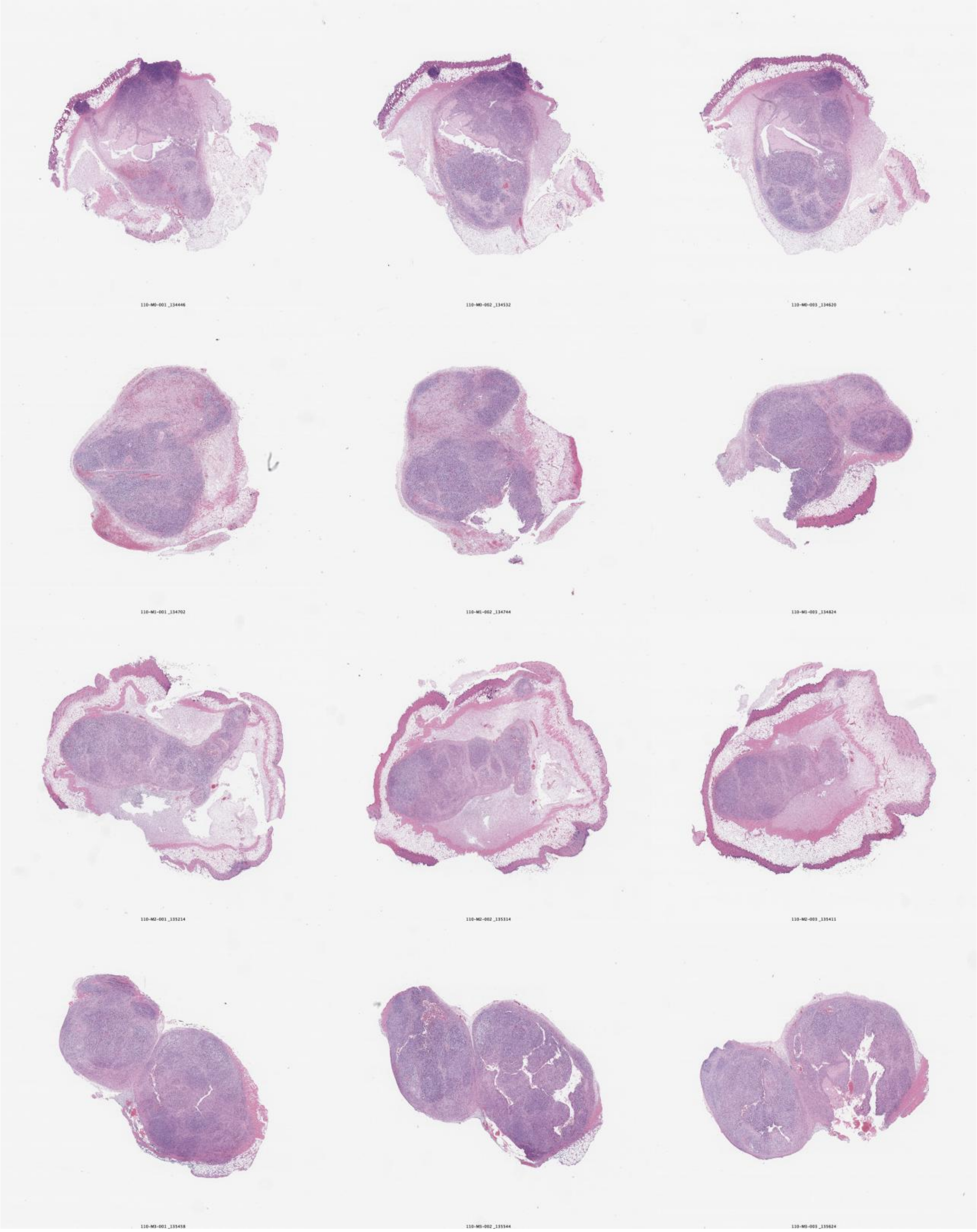


**Figure S3. Whole-slide H&E images of tumors following PTT. W**hole-slide hematoxylin and eosin (H&E) sections of tumors collected 5 h after treatment across PTT thermal dose groups. Each row represents an individual tumor, displayed as three serial sections taken at 0 µm.

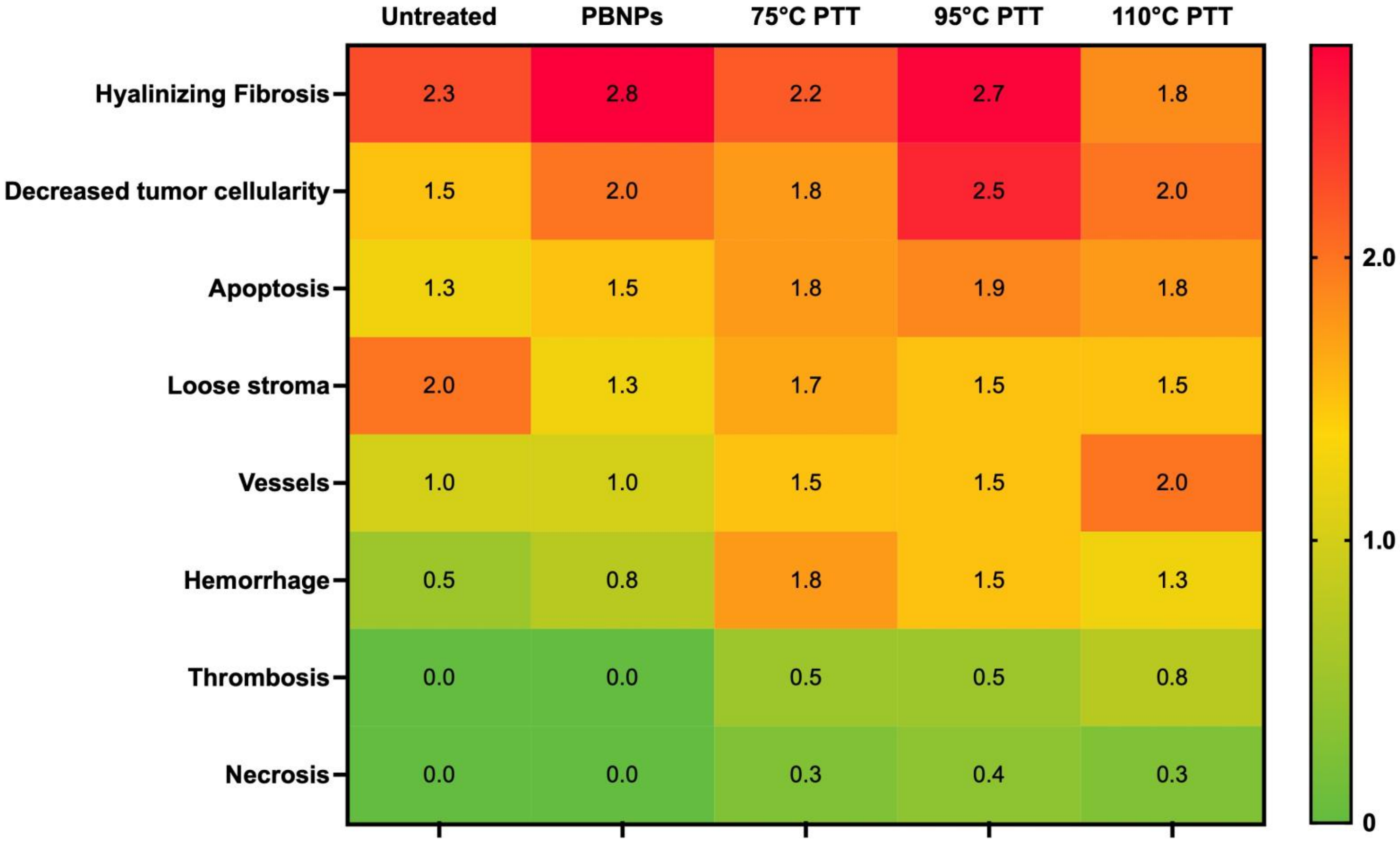


**Figure S4. Quantification of histopathologic features following photothermal therapy.** Heat map summarizing average pathology scores across treatment groups at 5 h post-treatment. Each row represents a scored histologic feature and each column a treatment group. Scores reflect the mean of three sections per tumor, averaged across 2-4 mice per group. Pathology features were graded on a 0-3 severity scale based on the percentage of tissue affected: 0 = normal (<5%), 1 = mild (5-33%), 2 = moderate (34-66%), and 3 = marked (>66%).

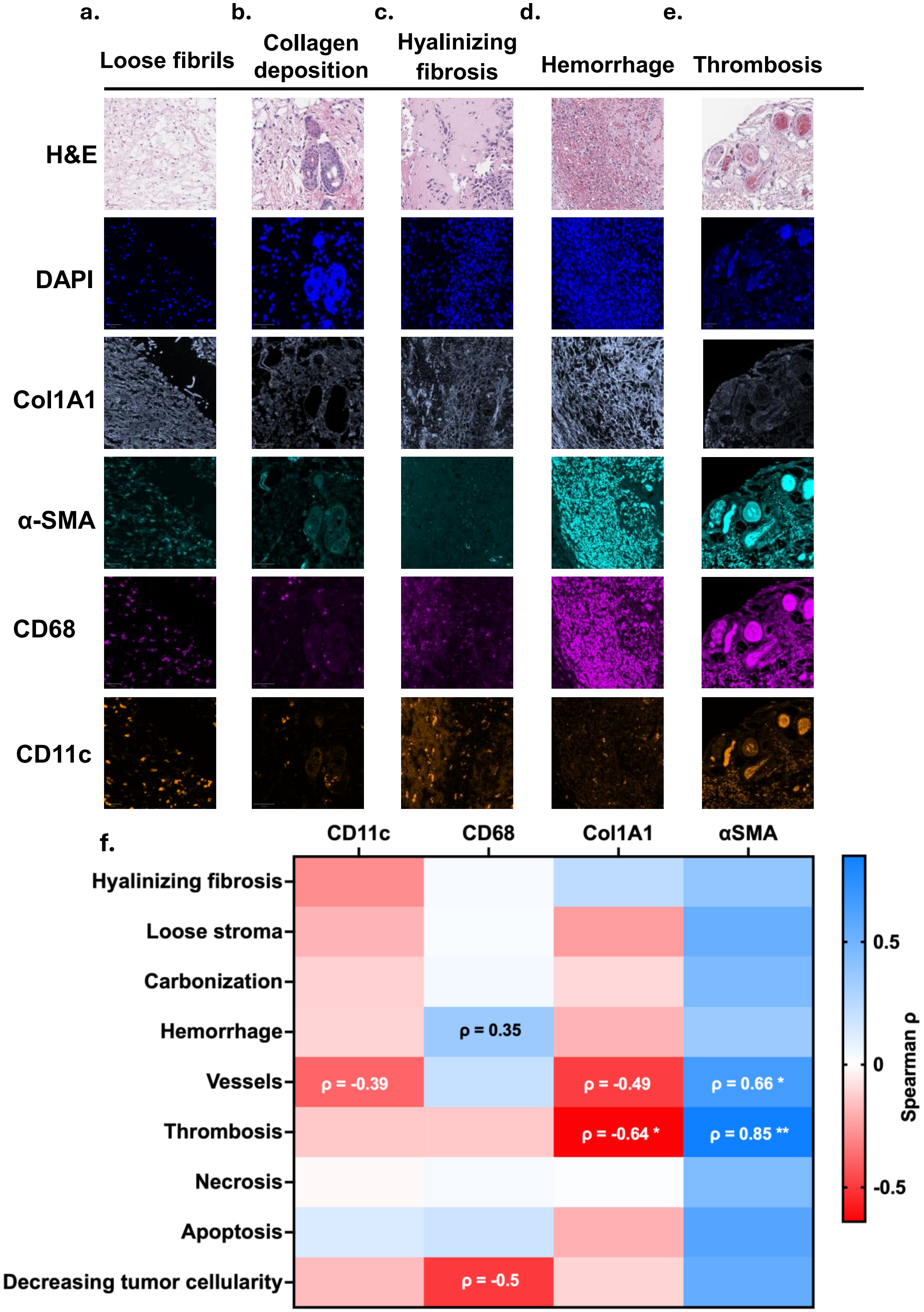



**Figure S5. PTT-associated histopathologic features correlate with stromal and innate immune remodeling.** Representative H&E-stained tumor sections collected 5 hours after PTT and corresponding immunofluorescence images (DAPI, Col1A1, α-SMA, CD68, CD11c) illustrating matrix integrity: (a) loose fibrillar stroma, (b) collagen deposition, (c) hyalinizing fibrosis; and vascular features: (d) hemorrhage, (e) vascular thrombosis. Scale bar, 50 µm. (f) Spearman correlation heatmap summarizing associations between semiquantitative pathology features and whole-image immunofluorescence signals. Colors indicate Spearman correlation coefficients with numerical values showing coefficient strength. Statistical significance was evaluated using Spearman’s rank test with two-tailed P values testing the null hypothesis that $\rho = 0$. $*p < 0.05$; $**p < 0.01$. Quantification reflects available stromal and tumor compartments from $n = 1–7$ mice per group, depending on treatment cohort. Because tissue availability varied across groups, these quantitative comparisons should be interpreted as descriptive trends.
